# Small size enables embryonic stem cells to sustain high growth rates, mitochondrial function and pluripotency

**DOI:** 10.64898/2026.12.23.776073

**Authors:** Ruyi Shi, Evgeny Zatulovskiy

## Abstract

Cell size is tightly controlled within healthy tissues, and its dysregulation often accompanies pathological conditions. Over the last decades, it has become apparent that proliferating somatic cells regulate their size mainly through size-dependent cell cycle progression, where smaller cells spend more time in G1 phase and gain more mass before committing to cell division. Yet how embryonic stem cells (ESCs) regulate their size, and whether size itself influences their behavior, remain unknown. Here, we address these questions by combining live-cell microscopy with high-speed image-enabled cell sorting, transcriptomics and differentiation assays. We show that mouse and human ESCs achieve size homeostasis primarily through size-dependent adjustment of growth rate, where larger cells grow more slowly than their smaller counterparts. This slower growth is accompanied by a reduced protein synthesis rate, lower expression of genes encoding ribosomal and mitochondrial proteins, and reduced ribosome biogenesis and mitochondrial content per unit volume. Changes in cell size are also associated with changes in pluripotency: larger mouse ESCs express lower concentrations of the key pluripotency factors OCT4 and NANOG and more readily exit pluripotency in response to differentiation cues. Taken together, our findings uncover size-dependent control of ESC growth and reveal cell size as a physiological variable that influences stem cell fate transitions.

## Introduction

Cell size is a fundamental feature of all cells. Each cell type in the body maintains its characteristic size range, and deviations from this range are frequently associated with altered function, senescence, and disease (Neurohr et al., 2019; Lengefeld et al., 2021; Lanz et al., 2022; Manohar et al., 2023; Bloomfield et al., 2026). To maintain size homeostasis, proliferating cells must coordinate biomass accumulation with cell division (Zatulovskiy & Skotheim, 2020). Cells born at different sizes can converge toward a characteristic size through size-dependent modulation of cell cycle progression, biomass accumulation rate, or both (Cadart et al., 2018; Ginzberg et al., 2018; Zatulovskiy & Skotheim, 2020).

In somatic cells, size control relies mainly on size-dependent G1/S cell cycle progression, with smaller cells delaying S-phase entry to enable more time for growth, while larger cells progress from G1 into S phase more rapidly (Cadart et al., 2018; Liu et al., 2018; Ginzberg et al., 2018; Xie & Skotheim, 2020; Zatulovskiy et al., 2020; Tan et al., 2021; Zhang et al., 2022). While this mechanism can maintain size homeostasis in somatic cells, it is unlikely to be sufficient for size control in embryonic stem cells, as they have a markedly abbreviated G1 phase (White & Dalton, 2005). Modulation of G1 duration alone therefore cannot fully compensate for stochastic cell size variation. One possibility is that instead of G1-phase, such cells may adjust S- or G2-phase durations according to cell size to enable sufficient cell growth. Alternatively, or simultaneously, cells can adjust their growth rates by enabling smaller cells to grow faster than larger cells, thereby reducing size variation across generations (Cadart et al., 2018; Zatulovskiy et al., 2022; Liu, Yan & Kirschner, 2024). In this study, we use time-lapse imaging, protein synthesis assays and flow cytometry to test these possibilities and reveal how mouse and human ESCs regulate their size.

Stem cells are typically much smaller than most somatic cell types (Hatton et al., 2023), suggesting that small size may be important for their function. This prediction is supported by recent studies showing that increased cell size reduces the potency of hematopoietic stem cells and that smaller size is associated with increased ‘stemness’ of cancer cells and corneal epithelium cells (De Paiva, Pflugfelder & Li, 2006; Li et al., 2015; Lengefeld et al., 2021). Proteomic studies have shown that size can affect gene expression profiles and behaviors of somatic cells: as cells grow larger, individual protein abundances do not all scale uniformly with cell size – concentrations of some proteins decrease with cell size, while the concentrations of others increase (sub-scaling and super-scaling proteins, respectively) (Lanz et al., 2022, 2024). These proteome rearrangements ultimately alter cell physiology and can, for example, promote cell senescence or modulate cell death (Neurohr et al., 2019; Lengefeld et al., 2021; Lanz et al., 2022; Chan et al., 2025; Zatulovskiy et al., 2026). Since stem cell fate transitions are highly sensitive to regulatory factor ratios (Bernasek et al., 2023), size-dependent changes in relative protein concentrations likely can bias cell fate decisions. For example, in *Arabidopsis* pluripotent progenitor cells, cell size has been shown to modulate the concentrations of key fate-determining factors, with a size threshold triggering commitment to stomatal fate (Gong et al., 2023; Fung et al., 2025).

Whether size affects the behavior of mammalian embryonic stem cells remains unknown. In this study we address this question by measuring the concentrations of key pluripotency factors and evaluating differentiation propensities of mouse ESCs of different sizes. Understanding how cell size affects stem cell behaviors could help explain and predict the extensive functional heterogeneity observed in stem cell populations and, potentially, inform the development of improved protocols for pluripotent stem cell maintenance and directed differentiation (Toyooka et al., 2008; Torres-Padilla & Chambers, 2014; Reimann et al., 2023).

## Results

### Embryonic stem cells maintain size homeostasis primarily by adjusting their growth rates

Proliferating cells can compensate for variation in their birth size in two ways: smaller-born cells either spend longer in the cell cycle or grow faster than their larger counterparts (**Figure 1A**). To determine which strategy operates in ESCs, we imaged mouse and human ESCs (mESCs and hESCs) expressing the fluorescent ubiquitination-based cell cycle indicator (FUCCI) using time-lapse fluorescence microscopy at 10-min intervals and tracked individual cells from birth to division (**Figure S1**). We used nuclear volume, which scales in direct proportion to cell volume and total protein content (Neumann & Nurse, 2007; Berenson et al., 2019; Marshall, 2020; Moriizumi et al., 2026), as a proxy for cell size (**Figure 1B, S2A**). To determine how cell growth and cell cycle progression change with cell size, we measured the timing of cell cycle progression, as well as cell size at the beginning of G1 (cell birth), at G1-to-S transition, and in the frame preceding the nuclear envelope breakdown (size at mitosis). The cell cycle phases were inferred from the fluorescence of red and green fluorescent components of the FUCCI reporter (**Figure 1C**) (Sakaue-Sawano et al., 2008; Pauklin & Vallier, 2013; Sakaue-Sawano et al., 2017; Ando et al., 2023; Matsuda et al., 2023).

**Figure 1.**
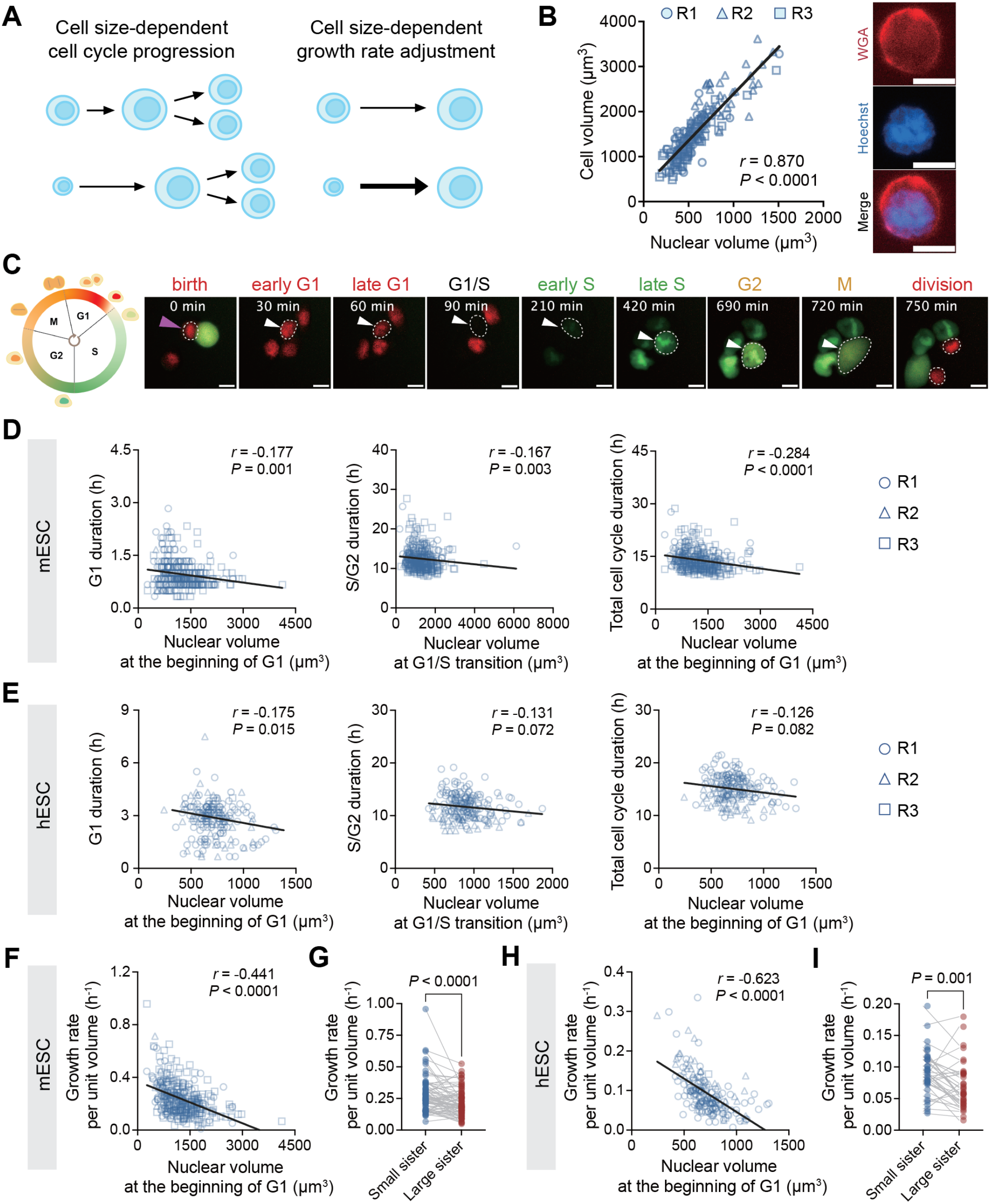
Embryonic stem cells maintain size homeostasis primarily by adjusting their growth rates. (A) Two strategies for maintaining cell size homeostasis: cells born smaller can compensate for the difference in size either by extending their cell cycle or by increasing their growth rates. (B) Proportional scaling of cell volume and nuclear volume in mESCs. Left: cell volume is plotted against nuclear volume for *n* = 177 cells from three independent biological replicates (R1–R3, cells from different replicates are shown with different symbols, as indicated in the figure). Cell and nuclear volumes were calculated based on their 2D projections after cell rounding upon trypsinization. Right: example cell images used for volume quantifications. Wheat germ agglutinin (WGA, red) labels the cell surface and Hoechst (blue) labels DNA. Scale bars, 5 µm. (C) Dynamics of tFucci(CA)5 reporter fluorescence in mESCs throughout the cell cycle. Time-lapse images of a representative cell show AzaleaB5-hCdt1(1/100)Cy(-) fluorescence in red and h2-3-hGem(1/110) in green. Arrowheads mark the tracked cell. Dashed lines outline nuclei. Scale bars, 10 µm. More detailed time series for mESC and hESC are shown in Figure S1. (D, E) Durations of G1, S/G2 stages, and the full cell cycle in mESCs (D) and hESCs (E), plotted against nuclear size. Nuclear volume was measured at the beginning of G1 for the G1 and full cycle plots, and at G1/S for the S/G2 plots. G1 was timed from birth to G1/S transition. (F–I) Size-dependent changes in ESC growth rates. Specific growth rates (growth rates per unit volume) are plotted against nuclear volume measured at the beginning of G1 in mESC (F) and hESC (H) Differences in specific growth rates between differently sized mESC (G) and hESC (I) sister cells are shown for 74 mESC and 38 hESC pairs. Sisters within the pairs are ordered by their nuclear volume at birth. Sister pairs are connected with gray lines in (G) and (I), and compared using two-sided Wilcoxon matched-pairs signed-rank tests. In (D) and (F), *n* = 328 mESCs. In (E) and (H), *n* = 191 hESCs. These cells were pooled from three biological replicates, which are shown with different symbols, labeled as R1–R3. In scatter plots, lines show linear fits and *r* denotes Spearman’s correlation coefficient.

We found that in both mouse and human embryonic stem cells, the duration of G1 and S/G2 stages of the cell cycle only modestly decreased with increasing cell size (**Figures 1D, E**). By contrast, the growth rates demonstrated a strong size-dependency: in both species, specific growth rate (growth rate per unit volume) significantly decreased with increasing cell size (**Figures 1F–I**). Within sister cell pairs, larger-born sister grew more slowly per unit volume than its smaller sister (**Figures 1G, I**). The negative correlation between cell size and growth rate therefore persisted among cells sharing a recent lineage history and a similar local environment.

These results indicate that cell size homeostasis in ESCs is predominantly controlled through size-dependent growth rate adjustment, which contrasts with somatic and adult epidermal stem cells, who mainly regulate their size through size-dependent cell cycle progression (Liu et al., 2018; Xie & Skotheim, 2020; Zatulovskiy et al., 2020).

### Protein synthesis rate in ESCs decreases with cell size independently of mTORC1–S6K signaling

Having shown that specific growth rates decrease with cell size in ESCs, we next sought to determine the underlying mechanisms that restrain growth in larger cells. Because protein constitutes the major fraction of cellular dry mass and supplies structural components and metabolic enzymes for cell growth, we hypothesized that the slower growth of larger ESCs might reflect reduced protein biosynthesis activity.

To measure protein synthesis rates, we used an O-propargyl-puromycin (OPP) incorporation assay (Hidalgo San Jose & Signer, 2019). Incorporated OPP was detected by fluorescence microscopy and flow cytometry, following fluorophore conjugation through a click chemistry reaction. Co-staining with carboxyfluorescein succinimidyl ester (CFSE), which labels total cellular protein, allowed us to estimate protein synthesis per unit protein mass (**Figure 2A and S2A**). As a proxy for cell size, in microscopy experiments we used nuclear volume, and in flow cytometry – forward scatter signal (FSC) (Tzur et al., 2011). Our measurements showed that the protein synthesis rate, expressed per unit protein mass in mESCs (OPP/CFSE ratio) and per unit cell size in hESCs (OPP/FSC), decreased with increasing cell size in both species (**Figures 2B–D and S2B, C**), consistent with the size-dependent decrease in cellular growth rates observed earlier.

**Figure 2.**
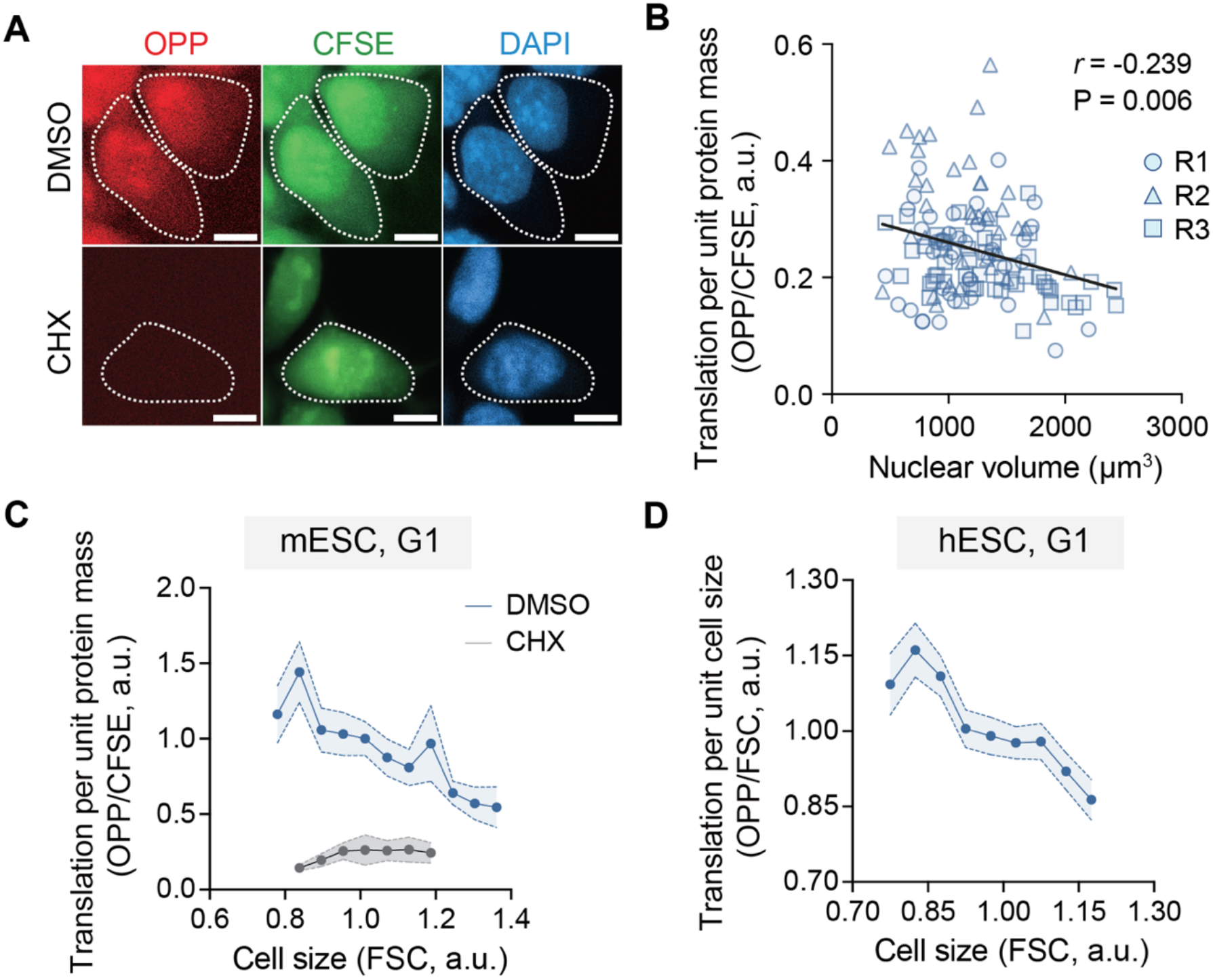
Protein synthesis rates decrease with cell size in ESCs. (A) Example images of mESCs labeled with O-propargyl-puromycin (OPP), total protein dye (CFSE) and DNA stain (DAPI). Translation inhibitor cycloheximide (CHX) was used to produce negative control samples for estimating the non-specific (background) signal in the OPP channel. Dotted outlines mark individual cells. Scale bars, 10 µm. (B) Protein biosynthesis rate per unit protein mass (OPP/CFSE fluorescence ratio) plotted against nuclear volume for mESCs, as measured by fluorescence microscopy. *n* = 132 cells from three biological replicates; different symbols distinguish the replicates (R1–R3). The line shows a linear fit. *r* denotes Spearman’s correlation coefficient. (C, D) Protein synthesis rate per unit protein mass (OPP/CFSE; C) or per unit cell size (OPP/FSC; D) plotted against cell size for G1-phase mESCs (C) and hESCs (D), as measured by flow cytometry. Forward scatter area (FSC) is used as a proxy for cell size. For mESCs (C), CHX-treated sample is shown as a negative control for OPP staining. Flow cytometry data were binned by cell size. Points and shaded areas in the plots denote means ± SEM for each cell size bin. Each variable is normalized to the mean of untreated cells. Each panel shows one of three biological replicates, with at least 990 mESCs and 1,900 hESCs per replicate. See also Figure S2 for individual cell measurements.

Having observed the size-dependent decrease in protein synthesis rate, we next sought to determine whether such decrease resulted from a reduction in mTORC1 pathway activity, a major regulator of translation and cell growth (Laplante & Sabatini, 2012). Using immunofluorescence microscopy, flow cytometry and immunoblotting methods we quantified the phosphorylation of ribosomal protein S6 relative to total S6 (pS6/S6), which is a commonly used readout for mTORC1 pathway activity (**Figure S3**) (Liu et al., 2013). Neither in mESCs nor in hESCs did we observe any decrease in pS6/S6 with cell size. Immunoblotting of the smallest and largest 15% of G1-phase mESCs, isolated by image-enabled cell sorting (ICS), even showed an increase in pS6/S6 in larger cells (**Figures S3F and S4**).

Taken together, these results show that larger ESCs exhibit lower protein synthesis activity, offering a plausible explanation for their lower growth rate per unit volume. Notably, this reduction in protein synthesis occurred despite maintained or elevated S6 phosphorylation, suggesting that it is mediated by mechanisms other than mTORC1 signaling.

### Cell size alterations are accompanied by widespread changes in mESC gene expression profiles

To identify possible molecular mechanisms underlying the reduction in translational activity and growth rate in larger cells, we next compared the gene expression profiles of small and large mESCs. To separate cells by size, we used image-enabled cell sorting (ICS), an approach that combines high-speed flow cytometry with cell imaging (**Figure 3A**) (Schraivogel et al., 2022). To exclude possible confounding effects of the cell cycle heterogeneity, we stained the cells with Hoechst DNA dye, gated them for G1-phase DNA content and sorted the smallest and largest 15% of this G1 population (**Figures 3A and S4**). Post-sort measurements confirmed an approximately 1.9-fold difference in cell volume between the small and large G1-phase mESC populations (**Figure 3B**). Bulk RNA sequencing (RNA-seq) of the sorted small and large cell populations was then performed in five independent biological replicates (**Supplementary Data S1**).

**Figure 3.**
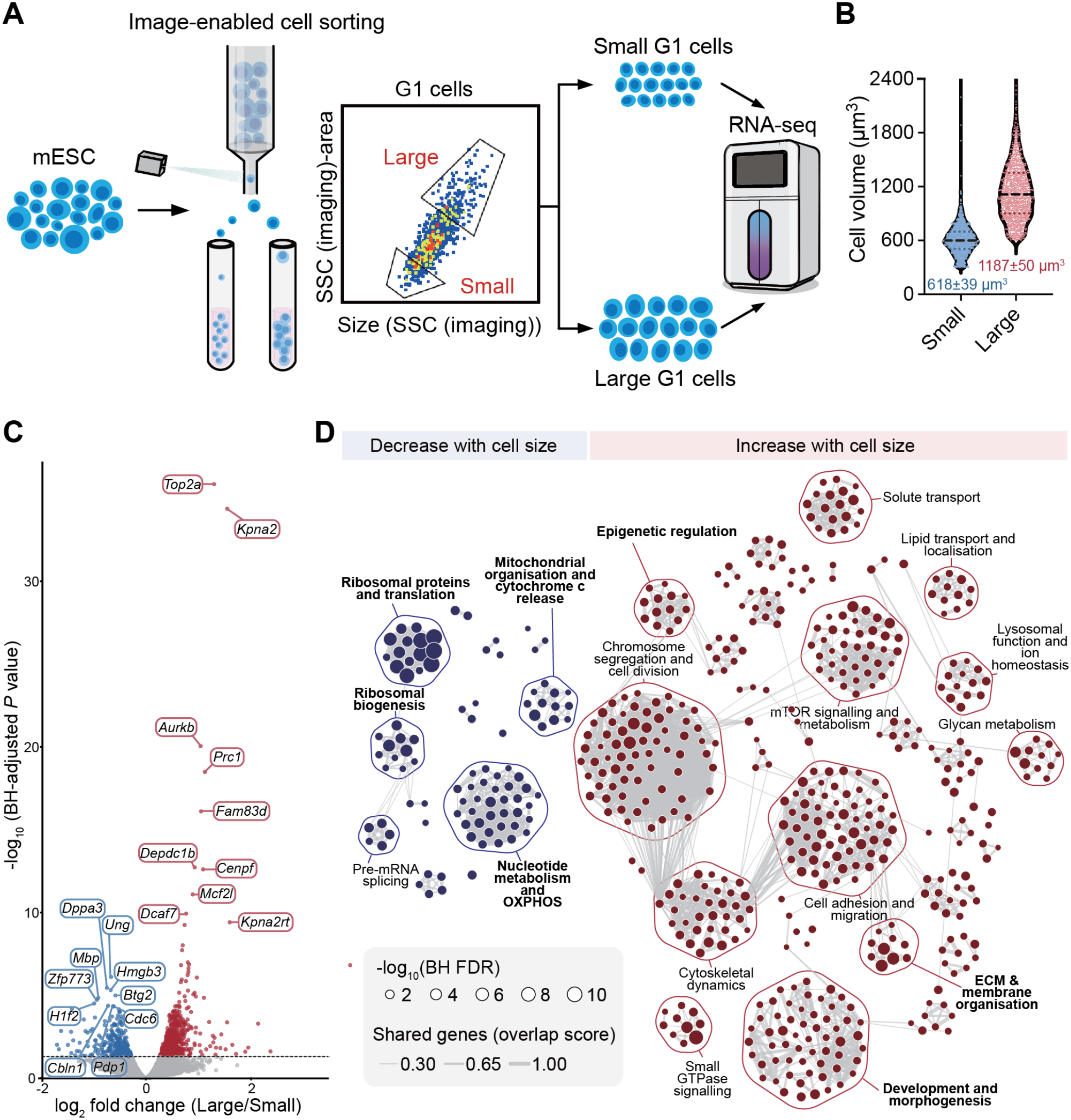
Gene expression profiles of G1-phase mESCs change with cell size. (A) Experiment schematic: image-enabled sorting (ICS) of the smallest and largest 15% of G1-phase mESCs for bulk RNA sequencing (RNA-seq). Each of five independent sorts yielded paired small- and large-cell samples. Detailed gating strategy is shown in Figure S4. (B) Post-sort small and large mESC volume distributions measured with a Coulter counter. Indicated values are the means ± SEM of the median cell volume from the five independent sorts. (C) Size-dependent changes in mESC gene expression profiles. Log_2_ fold gene expression changes (Large/Small) for 13,376 protein-coding genes with finite estimates are plotted against the adjusted *P* values. Red and blue dots mark genes whose expression is significantly upregulated in large and small cells, respectively (paired DESeq2 analysis, two-sided Wald test against zero). The dashed line marks the Benjamini–Hochberg (BH) threshold of 0.05. BH adjustment preceded restriction to protein-coding genes. The ten genes with the lowest adjusted *P* values in each direction are labeled. See Supplementary Data S1 for the detailed lists of all measured genes. (D) Gene set enrichment analysis of 4,534 Gene Ontology (GO) biological processes using 15,042 genes ranked by signed Wald statistic. Nodes represent terms enriched in small (blue, 98) or large (red, 468) cells at a BH false discovery rate (FDR) < 0.05. Node size reflects −log_10_(FDR). Edge width reflects leading-edge gene overlap (mean of the Jaccard index and overlap coefficient, minimum score 0.30). Terms were clustered by leading-edge overlap, and modules were ranked by the lowest adjusted *P* value among their terms. Outlines and descriptive labels highlight the top five modules in small cells and the top 12 in large cells. See Figures S5, S6 and Supplementary Data S2 for the detailed lists of enriched GO terms.

Differential expression analysis revealed distinct transcriptional programs in small and large G1 mESCs (**Figures 3C, D; S5, S6; Supplementary Data S2**). The set of genes whose expression decreased with cell size was enriched for ribosome biogenesis and cytoplasmic translation Gene Ontology (GO) categories, as well as oxidative phosphorylation and mitochondrial respiratory chain components (**Figures 3D and S5; Supplementary Data S2**). Genes whose expression increased with cell size, on the other hand, were mainly associated with embryonic development and morphogenesis processes, including extracellular matrix (ECM) and cytoskeletal organization, as well as metabolism and cell cycle progression (**Figures 3D and S6**).

Together, these results indicate that changes in cell size in mESCs are accompanied by global changes in gene expression programs. Notably, smaller mESCs showed higher expression of translation and energy production-associated genes, which may be contributing to the higher protein biosynthesis and faster growth rates observed in smaller cells.

### Ribosome biogenesis is reduced in larger mESCs

Our transcriptomic analysis revealed that the concentrations of mRNAs encoding the protein components of both 40S and 60S ribosome subunits, as well as translation initiation factors decreased with cell size in G1 mESCs (**Figures 4A–E**). We therefore sought to test if these changes in transcript concentrations resulted in a corresponding reduction in ribosomal protein concentrations. To do this, we chose S6 protein, an essential structural component of the 40S ribosome, and measured its protein-level expression in different-sized G1-phase mESCs by immunofluorescence flow cytometry. As a reference protein we used α-tubulin, whose amount scales in direct proportion to cell size, and whose concentration therefore remains constant (Lanz et al., 2022). Our flow cytometry analysis showed that while S6 amount increased with cell size, its scaling slope was significantly shallower than that of α-tubulin (**Figure 4F**), which means that S6 amount sub-scales with cell size, and therefore, its concentration decreased as cells get larger. This size-dependent decrease in S6 protein concentration is consistent with the transcriptomics data.

**Figure 4.**
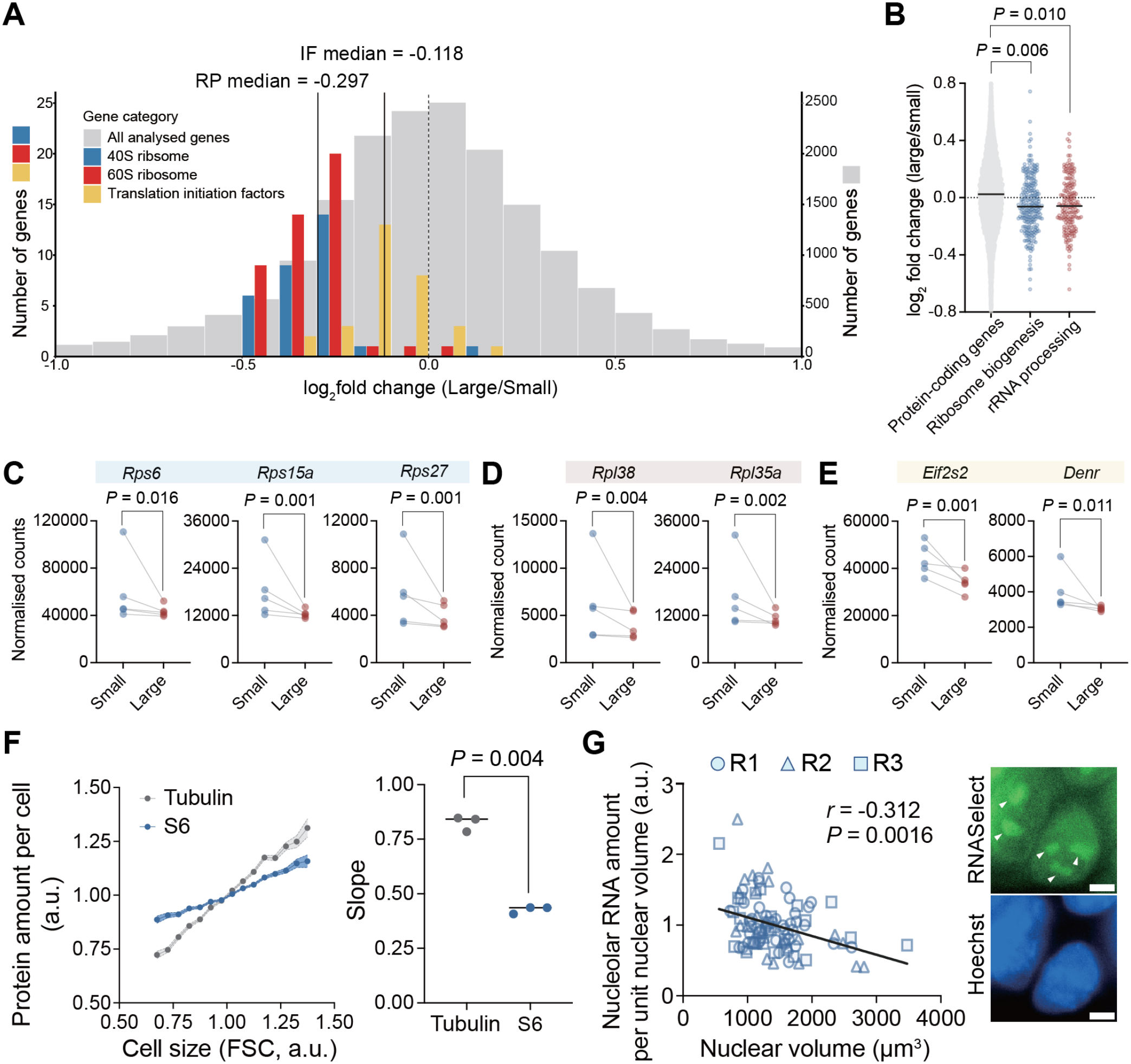
Ribosome biogenesis and translation-related gene expression is reduced in larger mESCs. (A) Size-dependent changes in the expression of genes encoding ribosomal proteins and translation initiation factors in G1 mESCs. The histogram shows the distribution of Log_2_ fold changes in gene expression (Large/Small G1 mESCs, five paired sorts) for all detected genes (gray), and for genes encoding 40S and 60S ribosome proteins (blue and red, respectively), and translation initiation factors (orange). The left axis shows gene counts for genes encoding 40S (31) and 60S (46) ribosomal proteins and translation initiation factors (30). The right axis shows gene counts for All measured genes. Solid lines mark the median Log_2_ fold change values for pooled ribosomal proteins (RP) and initiation factors (IF). The dashed line marks zero (size-independent expression). (B) Distribution of Log_2_ fold expression changes for genes involved in ribosome biogenesis (243) and rRNA processing (178). Each set was compared with other protein-coding genes. All groups exclude genes encoding structural ribosomal proteins or proteins listed in MitoCarta3.0. Bars mark medians. Brackets show nominal CAMERA *P* values. (C–E) DESeq2-normalized counts for representative 40S (C), 60S (D) and initiation factor (E) genes. Points represent individual samples. Lines connect small- and large-cell samples from the same sort (*n* = 5 pairs). Brackets show nominal two-sided Wald *P* values. (F) Left: Ribosomal protein S6 and α-tubulin amounts, measured by flow cytometry, plotted against cell size (FSC) in G1-phase mESCs. Each variable is normalized to its sample mean. Data were binned by cell size; points and shaded areas denote bin means ± SEM. Right: size-scaling slopes for tubulin and S6 proteins (i.e., the slopes of the linear fit between cell size and protein amount), calculated from the measurements shown in the left plot. Each dot represents a slope measurement from one biological replicate (*n* = 3). Bars show medians; *P* values are determined using a two-sided paired *t* test. (G) Left: background-corrected nucleolar RNASelect signal per unit nuclear volume, plotted against nuclear volume in mESCs (*n* = 100 cells from three biological replicates). Symbols distinguish replicates (R1–R3). The line shows a linear fit and *r* denotes Spearman’s correlation coefficient. Right: representative images showing RNASelect and Hoechst staining in mESCs. Arrowheads mark nucleoli. Scale bars, 5 µm. See also Figure S7 for additional scaling analyses.

To further explore the size-dependent changes in ribosome biogenesis, we next measured how nucleoli scaled with cell size. Nucleoli are the main site of ribosome biogenesis, where rRNA is synthesized and processed, and ribosomal subunits are assembled (Penman, Smith & Holtzman, 1966; Warner & Soeiro, 1967). Nucleolar size and RNA content can therefore serve as a readout of ribosome biogenesis activity (Buchwalter & Hetzer, 2017). To examine the nucleolar size-scaling, we stained mESCs with SYTO RNASelect, an RNA-selective fluorescent dye which can be used to visualize and quantify RNA-rich nucleoli (Miyake & McDermott, 2022) (**Figure 4G**). We quantified total nucleolar area and background-corrected nucleolar fluorescence in different-sized cells. Total nucleolar area increased in proportion to nuclear area, but the total nucleolar RNA fluorescence sub-scaled relative to nuclear volume, and therefore, the nucleolar fluorescence normalized to nuclear volume decreased with cell size (**Figures 4G and S7**), suggesting that ribosome biogenesis activity is reduced in larger cells.

Taken together, our transcriptomics, S6 protein and nucleolar RNA measurements indicate that ribosomal concentration and biogenesis rates are reduced in larger mESCs, which may explain the lower protein biosynthesis rates observed in larger cells.

### Mitochondrial content subscales with cell size in mESCs

In addition to translation-related genes, our RNA-seq analysis also identified mitochondrial respiratory pathway components among the genes demonstrating the strongest downregulation in large mESCs (**Figures 3D and S5**). Given that such mitochondrial sub-scaling may lead to reduced energy production and thereby contribute to the size-dependent decrease in mESC growth rates, we next examined how the expression of individual genes encoding mitochondrial components changed with cell size. We found that the expression of most oxidative phosphorylation (OXPHOS) genes decreased in larger cells (**Figure 5A and S8A**). In contrast, glycolysis-related genes showed no overall shift in relative expression between the small and large cell populations (**Figure S8B**). Interestingly, the size-dependent decrease in OXPHOS gene expression was specific to nuclear-encoded OXPHOS genes, whereas the expression of most mitochondrial-DNA-encoded OXPHOS genes remained unchanged or even increased with cell size (**Figure 5A and S8A**).

**Figure 5.**
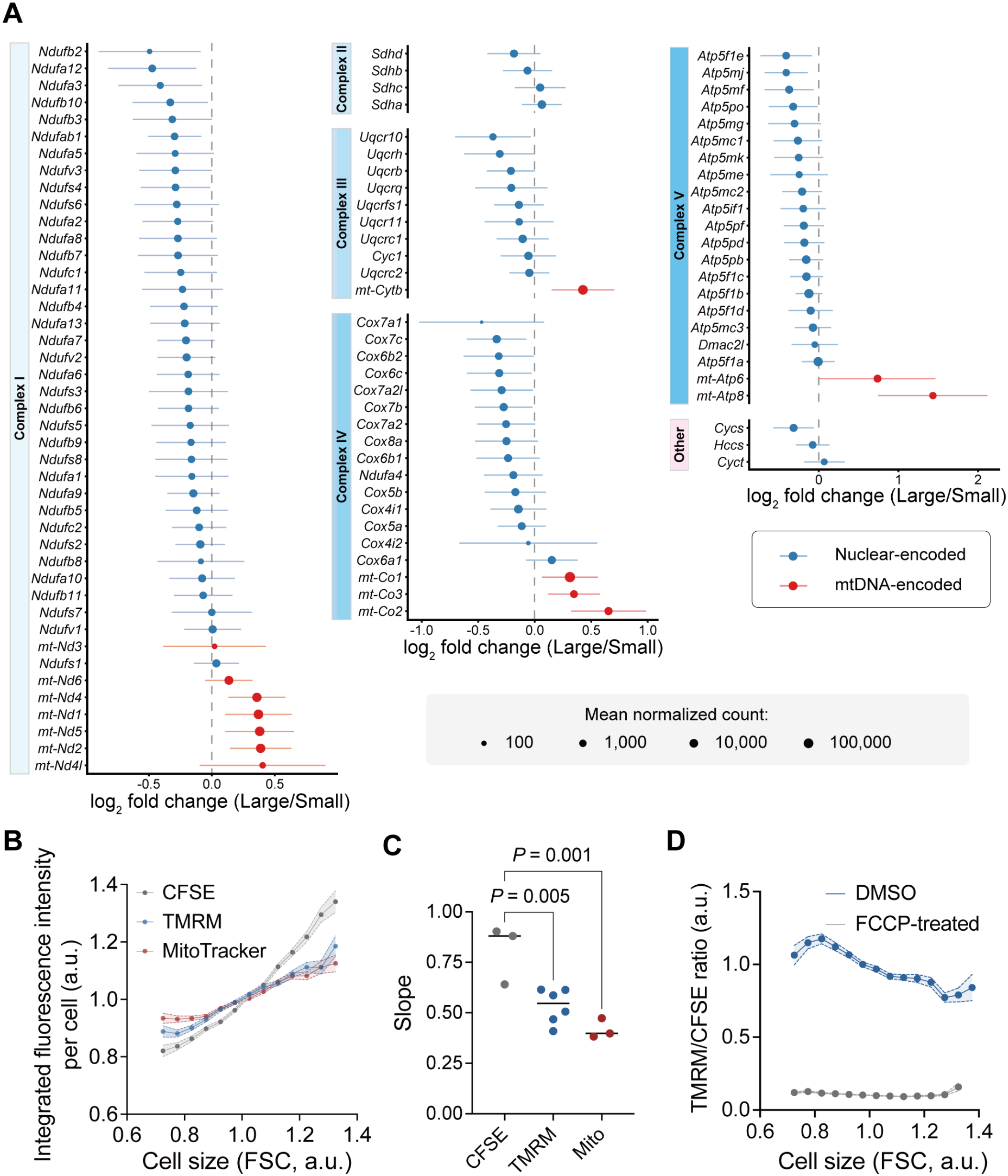
Mitochondrial content subscales with cell size in mESCs. (A) Size-dependent changes in the expression of genes encoding mitochondrial proteins. The plot shows DESeq2 log_2_ fold changes (Large/Small G1 mESCs) in gene expression, alongside 95% Wald confidence intervals, for 99 oxidative phosphorylation (OXPHOS) genes grouped by respiratory complex or associated function. Point size reflects the mean normalized count for a given gene across ten samples from five paired sorts. Nuclear-encoded genes are shown in blue and mitochondrial DNA (mtDNA)-encoded genes – in red. Dashed lines mark zero (size-independent expression). Full distribution of OXPHOS and glycolysis gene expression changes is shown in Figure S8. (B) Mitochondrial scaling with cell size. MitoTracker Green, TMRM, and CFSE fluorescence intensities are plotted against cell size (FSC) for G1 mESCs, as measured by flow cytometry. Each variable is normalized to its sample mean. n = 3 biological replicates; at least 20,000 cells were measured per replicate. (C) Size-scaling slopes of CFSE, TMRM and MitoTracker Green (labeled “Mito”) intensities, calculated from the measurements shown in (B). Each dot represents a slope measurement from one biological replicate (*n* = 3 replicates for CFSE and MitoTracker, and 6 for TMRM). Bars show medians. Brackets denote two-sided Dunnett-adjusted *P* values versus CFSE after ordinary unpaired one-way ANOVA. (D) TMRM/CFSE fluorescence ratio plotted against cell size (FSC) in untreated and FCCP-treated G1 mESCs. FCCP is used as a negative (mitochondrial depolarization) control. The plot shows one of three biological replicates (at least 26,000 G1 cells per replicate). In (B) and (D), the data were binned by cell size, and the points and shaded areas denote means ± SEM for each cell size bin.

To determine whether the changes in OXPHOS gene expression resulted in a size-dependent reduction in mitochondrial abundance and function, we stained live mESCs with fluorescent mitochondrial probes – tetramethylrhodamine methyl ester (TMRM) and MitoTracker Green, alongside the total protein staining with CFSE, which was used as a scaling reference for mitochondria quantification. MitoTracker Green labels the overall mitochondrial content, while TMRM is a membrane potential-sensitive dye, which reports mitochondrial functionality and fitness (Scaduto & Grotyohann, 1999; Presley, Fuller & Arriaga, 2003). The total cellular intensity of TMRM signal is therefore a product of the amount of mitochondria in the cell and their membrane potential, reflecting their functionality. Our flow cytometry analysis showed that MitoTracker fluorescence demonstrated a lower size-scaling slope compared to CFSE, indicating that mitochondrial content increased with cell size slower than the total protein content (**Figure 5B,C**). The TMRM scaling pattern and slope values were similar to those of the MitoTracker, and consistently with this, the ratio between TMRM and CFSE decreased with cell size (**Figure 5D**). This suggests that the overall mitochondrial concentration per unit cell mass decreased with cell size, while the membrane potential of those sub-scaling mitochondria remained intact, since the TMRM-to-MitoTracker ratio did not change.

Overall, these results indicate that the downregulation of nuclear-encoded OXPHOS gene expression results in a decreased mitochondrial concentration per unit mass in larger mESCs.

### Larger mESCs have lower concentrations of pluripotency factors and more readily exit pluripotency in response to retinoic acid

Having investigated how ESCs control their size, we next sought to understand how cell size affects ESCs behavior – in particular, their pluripotency and susceptibility to differentiation stimuli. Our RNA-seq analysis showed that genes related to embryonic development and morphogenesis were upregulated in larger cells (**Figure 3D**). The GO terms enriched among these size-dependent developmental genes included gastrulation, primary germ layer formation, neural tube closure and neuron projection extension (**Figures 3D and S6; Supplementary Data S2**). This suggested that larger ESCs may be more prone to differentiation due to a size-dependent shift in the balance between pluripotency and differentiation factors (**Figure 6A**).

**Figure 6.**
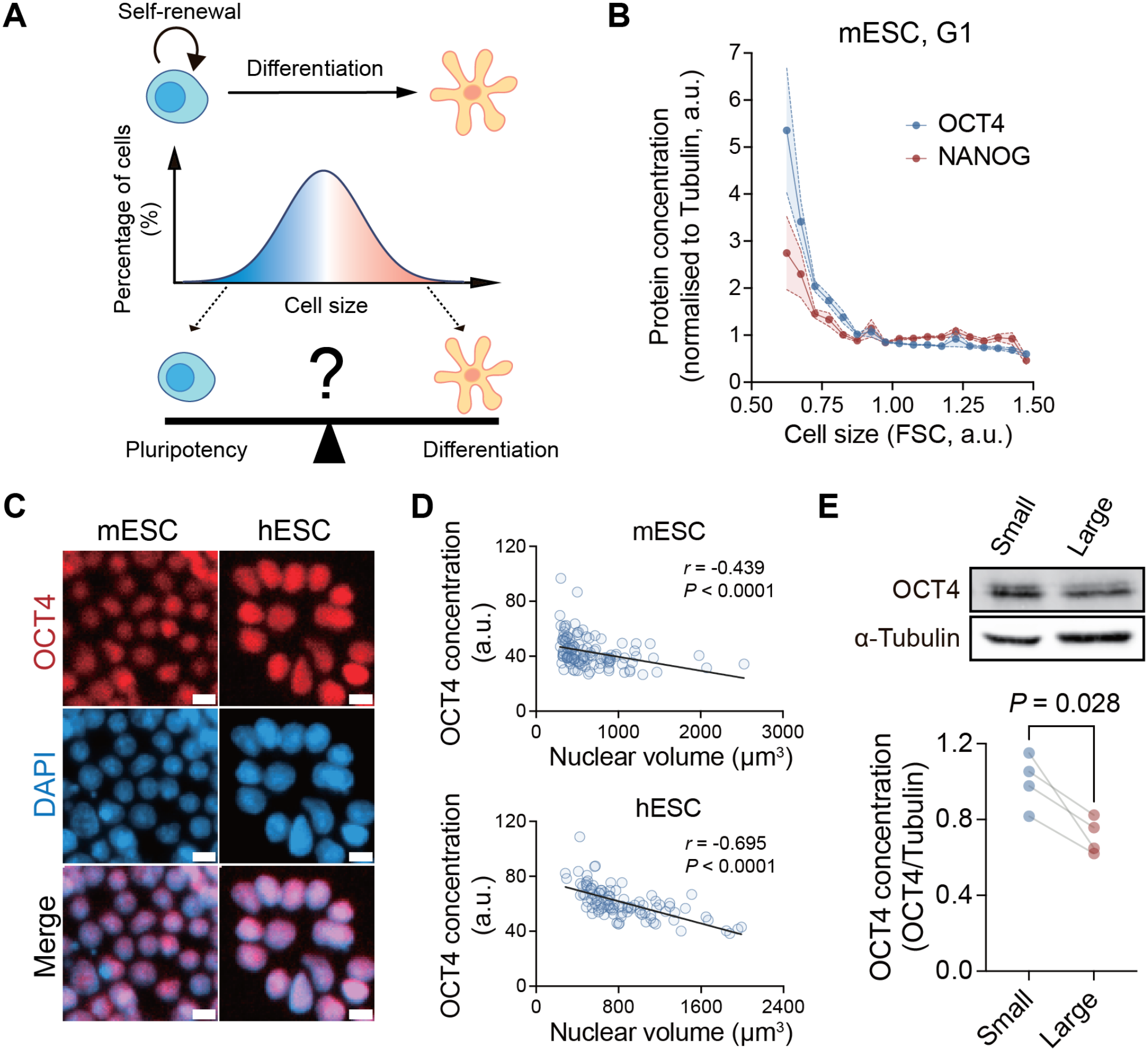
OCT4 concentration decreases with cell size in mouse and human ESCs. (A) Schematic of the size-dependent cell fate bias hypothesis: cell size can shift the balance between regulatory factors promoting self-renewal and differentiation and thereby modulate cell fate. (B) OCT4 and NANOG protein concentrations (OCT4/α-tubulin and NANOG/α-tubulin immunofluorescence ratios) plotted against cell size (FSC), as measured by flow cytometry in G1 mESCs. Each variable is normalized to its sample mean. Data are binned by cell size, and points and shaded regions denote the means ± SEM for each cell size bin. Three biological replicates were analyzed, with at least 18,000 cells per replicate. (C) Representative images of OCT4 immunofluorescence (red) and DAPI staining (blue) in mESCs and hESCs. Scale bars, 10 µm. (D) OCT4 concentration (integrated nuclear OCT4 fluorescence divided by nuclear volume) plotted against nuclear volume in mESC (top) and hESC (bottom). Each point represents one cell (n = 120 cells for mESCs and 100 cells for hESCs). Lines show linear fits, and *r* denotes Spearman’s correlation coefficient. (E) Representative OCT4 and α-tubulin immunoblots (left) and quantification of OCT4/α-tubulin band-intensity ratios (right) in small and large G1 mESCs, isolated by ICS. Lines connect fractions from the same sort. n = 4 paired biological replicates, compared using a two-sided paired *t* test.

To test if small and large ESCs differ in their pluripotency factor concentrations, we first used flow cytometry to measure OCT4 and NANOG concentrations in G1-phase mESCs. For internal normalization, we used α-tubulin, whose concentration remains constant across cell sizes. We found that both OCT4 and NANOG concentrations (i.e., OCT4/α-tubulin and NANOG/α-tubulin ratios) decreased with cell size in G1 mESCs (**Figure 6B**). We further confirmed the size-dependent decrease in OCT4 concentration using immunofluorescence microscopy and immunoblotting (**Figures 6C–E**). Immunofluorescence microscopy showed that nuclear OCT4 concentration decreased with nuclear size in both mESCs and hESCs (**Figure 6D**). Immunoblotting analysis of ICS-sorted small and large G1-phase mESC populations further confirmed that larger cells had lower concentrations of OCT4 (**Figure 6E**). Thus, larger ESC size was associated with reduced concentration of core pluripotency factors.

To test whether the size-dependent changes in pluripotency factor concentrations resulted in an altered differentiation propensity, we isolated small and large mESCs using ICS and exposed them to the same differentiation stimulus. Because cell-cycle state can influence the differentiation propensity of pluripotent stem cells (Pauklin & Vallier, 2013), we stained our cells with Hoechst and sorted only cells with a G1 DNA content for the subsequent analysis (**Figures 7A and S4**). We sorted the smallest and largest 15% of these G1 mESCs, and confirmed that the average cell volumes in these two populations differed by approximately 1.8-fold (**Figure 7B**). After sorting, both populations were replated, and immediately treated with 1 µM retinoic acid (RA) for 36 h to induce differentiation (Zhang et al., 2015). After RA treatment, the cells were fixed and co-stained with antibodies against a pluripotency marker NANOG and a neuroectodermal differentiation marker SOX1 (**Figure 7A, C**). Based on NANOG and SOX1 expression, cells were classified as pluripotent (NANOG-high, SOX1-low), differentiated (NANOG-low, SOX1-high) or transitional (intermediate expression) (**Figure 7C**). After identical RA treatment, the progeny of large mESCs contained a significantly higher fraction of differentiated cells than the progeny of small mESCs (61.7 ± 2.6% versus 42.1 ± 2.4%) and a lower fraction of pluripotent cells (3.0 ± 0.4% versus 10.1 ± 1.8%) (**Figures 7C, D**).

**Figure 7.**
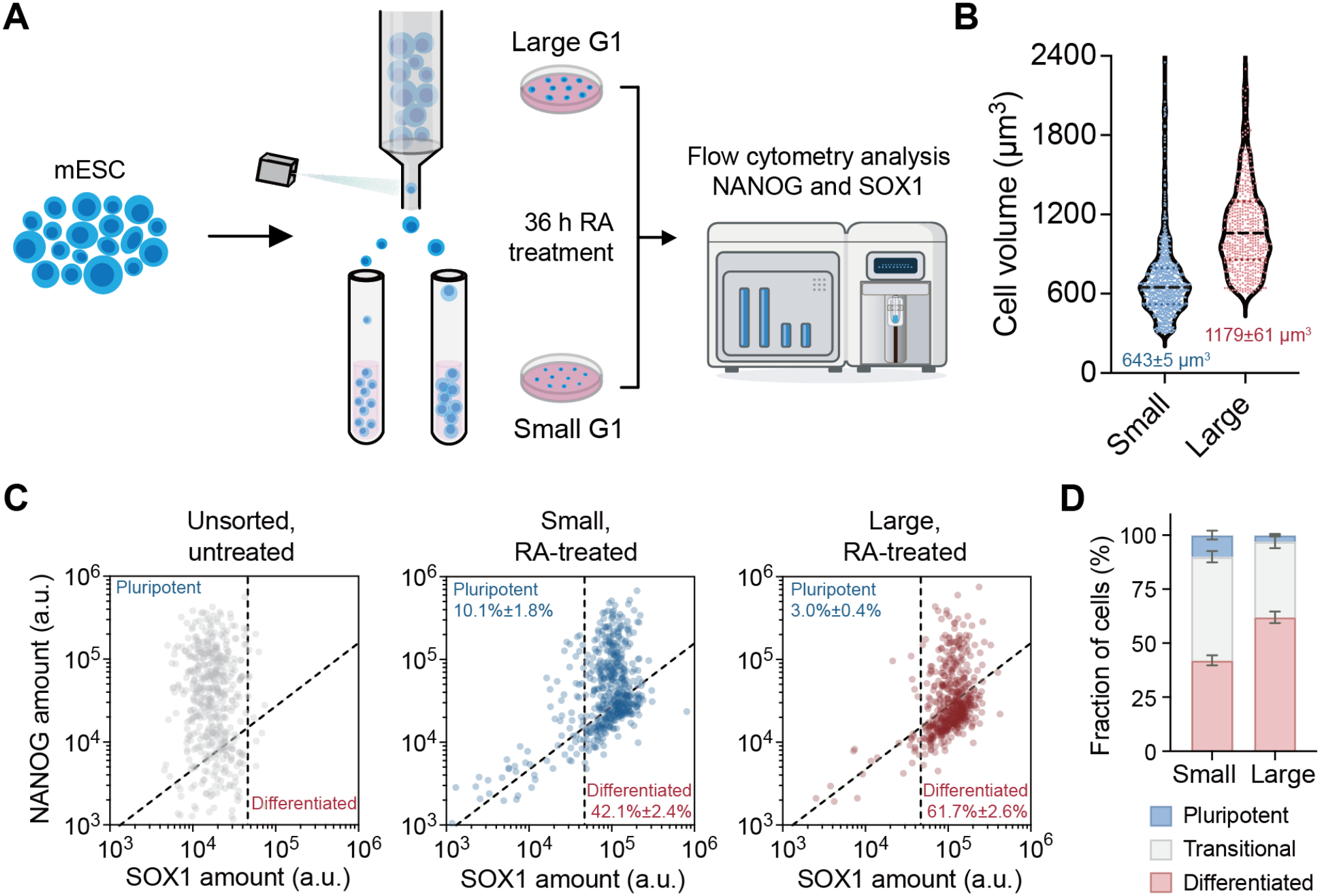
Larger mESCs more readily exit pluripotency in response to retinoic acid stimulation. (A) Experiment schematic: the smallest and largest 15% of G1 mESCs were sorted by ICS, replated and immediately stimulated with 1 µM retinoic acid (RA) for 36 h. After this treatment, the cells were analyzed for pluripotency (NANOG) and differentiation (SOX1) marker expression by flow cytometry. (B) Post-sort cell volume distributions of small and large G1 mESC populations, measured with a Coulter counter (prior to RA exposure). Indicated values are means ± SEM of the median cell volumes from three independent sorts. (C) NANOG and SOX1 immunofluorescence intensity distributions in unsorted untreated mESC population, and in sorted small and large G1 mESCs following a 36 h RA treatment. Each point represents one cell. Dashed lines define the gates. Shown percentages are means ± SEM across three independent biological replicates. (D) Proportions of cells classified as pluripotent (NANOG-high, SOX1-low), differentiated (NANOG-low, SOX1-high) or transitional (the two remaining gate combinations) after RA treatment. Bars show means and error bars indicate SEM across three independent replicates.

Taken together, these results show that an increase in ESC size is accompanied by a decrease in pluripotency factor concentrations and increase in developmental gene expression. This results in a greater propensity of large ESCs to exit pluripotency and differentiate upon exposure to a differentiation stimulus.

## Discussion

In this study, we identify growth rate adjustment as the main mechanism of size homeostasis in mouse and human ESCs. Cells that were smaller at the beginning of G1 phase showed higher subsequent growth rates per unit volume (**Figure 1**). Such adjustment can prevent size differences arising from unequal division or fluctuations in growth rate from accumulating and amplifying across cell generations. This may be particularly important in rapidly proliferating ESCs. Growth rate adjustment can also help preserve cellular size and function during rapid expansion under changing conditions, such as variable nutrition (Khurana et al., 2023).

Most previous studies investigating size control mechanisms were performed in somatic cells and focused mainly on size-dependent cell cycle progression as the principal mechanism (Liu et al., 2018; Xie & Skotheim, 2020; Zatulovskiy et al., 2020; Tan et al., 2021; Xie et al., 2025). While the cell cycle duration may similarly be slightly shortened in larger ESCs, the major role in maintaining cell size homeostasis in ESCs is played by size-dependent growth rate adjustment (**Figure 1**). However, such growth rate adjustment is not unique to ESCs. It was previously shown that mammalian somatic cells can also adjust their growth rate alongside the cell cycle duration (Cadart et al., 2018; Ginzberg et al., 2018; Zatulovskiy et al., 2022; Liu, Yan & Kirschner, 2024). The balance between these mechanisms may depend on the developmental state and culture conditions. In ESCs, the rapid cell cycle with a very short G1 phase (White & Dalton, 2005) leaves less room for size correction through changes in G1 duration, thus shifting the emphasis to growth rate adjustment.

The molecular mechanisms underlying the size-dependent growth rate adjustment are currently unknown. Protein accounts for a substantial fraction of mammalian cellular dry mass (Széliová et al., 2020), making reduced protein synthesis a plausible mechanism underlying the slower growth of larger ESCs. We found that protein synthesis activity decreases with cell size in both mESCs and hESCs (**Figure 2**). This reduction is consistent with our observation that ribosomal gene expression and overall ribosome biogenesis are reduced in larger cells (**Figures 3 and 4**). However, which signaling pathways drive this reduction remains unclear. An obvious candidate was mTORC1 signaling, which is a key signaling module controlling ribosome biogenesis, translation and overall cell growth. However, we observed no reduction in mTORC1 activity in larger cells, which argues against this mechanism. This observation is consistent with earlier findings that size-dependent growth rate reduction in cultured retinal pigment epithelium (RPE) cells happens even when mTORC1 is inhibited with rapamycin (Zatulovskiy et al., 2022). In hematopoietic stem cells (HSCs), whose small size is crucial for their function, the mTORC1 activity did not change with cell size either (Lengefeld et al., 2021).

One possibility is that the observed reduction in ribosome biogenesis and cellular growth rates may result from the activation of cellular stress or starvation response pathways. It was shown that increased cell size can drive starvation-like proteome changes in budding yeast and mammalian cells (Lanz et al., 2024). As cells enlarge, uptake of major nutrients such as glucose and glutamine fails to keep pace with cell volume, which may contribute to this starvation-like response (Meliala et al., 2025). Nutrient signaling therefore offers a possible mechanism for reduced ribosome biogenesis – for example, it was shown that under glucose restriction, AMPK can inhibit the RNA polymerase I initiation factor TIF-IA and thereby suppress rRNA synthesis and ribosome biogenesis (Hoppe et al., 2009).

Reduced mitochondrial function offers another possible explanation for the decline in growth rates. In our data, the expression of OXPHOS genes decreases with cell size, and larger mESCs have lower mitochondrial content and TMRM signal per unit cell size. Such mitochondrial dilution could limit growth directly, by restricting energy and biosynthetic precursor supply, or indirectly, by inhibiting translation through stress signaling. Mitochondrial ATP production is required for biomass accumulation: inhibiting ATP synthase with oligomycin reduced single-cell mass accumulation in mouse lymphocytic leukemia cells without acutely preventing division (Kang et al., 2020). Respiration also supports proliferation by providing electron acceptors for aspartate synthesis (Birsoy et al., 2015; Sullivan et al., 2015). Indirectly, translation can be suppressed by the integrated stress response (ISR), in which eIF2α phosphorylation reduces global protein synthesis (Pakos-Zebrucka et al., 2016; Costa-Mattioli & Walter, 2020). Mitochondrial defects can trigger the ISR, for example, via the stress-sensor protein DELE1 and its downstream kinase HRI (Fessler et al., 2020; Guo et al., 2020), or via the amino acid sensor GCN2, which responds to asparagine depletion caused by insufficient NAD⁺ regeneration (Mick et al., 2020). Recent findings that A549 cell enlargement during doxorubicin treatment induces eIF2α phosphorylation and protein synthesis suppression, which can be prevented by restoring cytosolic NAD⁺ regeneration, support the putative role of mitochondria-induced ISR in size-dependent growth rate adjustment (Meliala, 2026).

How mitochondrial content and function scale with cell size differs between biological systems. In cultured *Drosophila* cells, mitochondrial content increased in proportion to cell size, whereas size-normalized respiration and membrane potential peaked in intermediate-sized cells, suggesting an optimal cell size (Miettinen & Björklund, 2016). A similar membrane potential pattern was observed in other cell types, including human cells. In contrast, larger G0/G1 HSCs had lower mitochondrial concentrations and ATP levels than smaller HSCs, which is similar to our observations in embryonic stem cells (Lengefeld et al., 2021). Mitochondria and growth may also influence each other: in fission yeast, cells born with a below-average amount of mitochondria grow more slowly and therefore add more mitochondria before dividing, so that all cells reach a similar mitochondrial volume at division (Chacko et al., 2025). Whether such feedback operates in ESCs remains unknown. On the other hand, it is possible that slower-growing large cells may simply need less mitochondrial capacity because their biosynthetic demand is lower. Measuring respiration, ATP synthesis, NAD⁺/NADH balance and nutrient uptake, and testing whether restoring a limiting resource preferentially increases growth in larger cells would help distinguish between these possibilities.

The upregulation of developmental genes in larger G1 mESCs prompted us to examine whether cell size affects cellular responses to differentiation cues. We found that larger ESCs had lower OCT4 and NANOG concentrations. Following the same differentiation-inducing RA treatment, cultures derived from larger G1 mESCs contained a higher fraction of differentiated cells and a much lower fraction of cells that remained pluripotent (**Figure 7**). This suggests that pre-existing molecular differences between small and large ESCs underlie their different response to the same differentiation cue. For example, the upregulation of developmental genes and downregulation of pluripotency factors in larger ESCs may shift the balance between self-renewal and differentiation signaling pathways, making large cells more prone to differentiation (**Figure 6A**). Proteomic studies in somatic cells showed that individual protein concentrations change differently as mammalian cells enlarge (Lanz et al., 2022), and that such differential scaling of regulatory proteins results in a size-dependent bias in cell fate decisions, including decisions to divide, die, or undergo senescence (Neurohr et al., 2019; Zatulovskiy et al., 2020; Zhang et al., 2022; Lanz et al., 2022; Manohar et al., 2023; Zatulovskiy et al., 2026). Similarly, cell size can also influence the timing of developmental transitions and the choice of cell fate (Fung & Bergmann, 2023). In *Xenopus laevis* embryos, the onset of large-scale zygotic genome activation correlated more closely with blastomere size than with time after fertilization or the number of preceding divisions, and experimentally reducing cell size advanced this transition (Chen et al., 2019). In *Volvox carteri*, cell size at the end of cleavage determined whether a cell adopted a reproductive or somatic fate (Kirk et al., 1993). Size thresholds also influence how long cells continue to divide asymmetrically during embryonic development. In the *C. elegans* germline, reducing cell size below a critical threshold disrupted polarity and induced a premature switch to symmetric division (Hubatsch et al., 2019). In *Arabidopsis*, meristemoids became progressively smaller with each asymmetric division until they reached a size threshold for commitment to stomatal fate (Gong et al., 2023). Most neuroblasts in the central brain of *Drosophila* pupae likewise shrank before exiting the cell cycle, and perturbations that prevented shrinkage also prolonged proliferation (Homem et al., 2014). In cultured mouse mesenchymal stem cells, changes in cell volume biased lineage choice, with osmotic compression favoring osteogenesis and swelling favoring adipogenesis (Guo et al., 2017). In human development, the effects of cell size on subsequent cell fates are apparent as early as the two-cell embryo stage, when the blastomere with the larger cross-sectional area tends to divide first and subsequently generate more epiblast cells that contribute to the future body (Zernicki-Glover et al., 2024). Moreover, the first cell internalized during the 8- to 16-cell transition is more often a descendant of the first-dividing blastomere (Junyent et al., 2024). This suggests that size control may be important for ensuring timely developmental transitions and proper cellular composition of the embryo.

ESC populations are known to be highly heterogeneous in their molecular and functional states: key pluripotency factors vary several-fold in concentration among genetically uniform cells, and low-expressing cells are most prone to differentiate (Toyooka et al., 2008; Torres-Padilla & Chambers, 2014; Reimann et al., 2023). This heterogeneity has often been attributed to stochastic fluctuations, but our results suggest that much of it may reflect cell size heterogeneity. For example, we found that changes in cell size are associated with changes in OCT4 and NANOG concentrations. This may explain the heterogeneous response of the cells to the same stimulus. For instance, it was shown that changing OCT4 dosage can redirect ESC fate (Niwa, Miyazaki & Smith, 2000), and that endogenous OCT4 fluctuations can bias pluripotent cell fate decisions (Strebinger et al., 2019).

The enrichment of genes involved in extracellular matrix organization in larger G1 mESCs also raises the possibility that cell size may influence the presentation of extracellular cues. In our transcriptomic results, larger cells expressed higher levels of *Hspg2* and *Agrn*, which encode the heparan sulfate proteoglycans perlecan and agrin, respectively. Perlecan facilitates FGF2 binding to its receptors (Aviezer et al., 1994), and heparan sulfate promotes exit from self-renewal in mESCs through FGF–ERK signaling (Kraushaar, Yamaguchi & Wang, 2010). Size-dependent changes in extracellular matrix composition could therefore modulate local growth factor availability and influence the state in which cells encounter differentiation cues. Whether such changes contribute to the differential responses of small and large mESCs to RA remains to be tested.

It is worth noting that our study focused deliberately on natural size variation. This approach carries both strengths and limitations. Rather than manipulating size pharmacologically, we isolated small and large cells from unperturbed populations. This avoids the off-target effects of drugs commonly used to alter size, which can compromise ESC morphology and viability, but it also means that most of our findings establish associations rather than causality. Moreover, cells that differ naturally in size inevitably differ in other properties that co-vary with size, and these cannot be fully disentangled from size itself. Therefore, further studies involving manipulations of cell size and individual molecular pathways are required to mechanistically understand the causal relationship between ESC size and fate decisions. Future work will also need to define the molecular basis of size-dependent growth rate modulation and the role of mitochondrial sub-scaling in this process. Direct measurements and manipulations of ATP levels, NAD⁺/NADH ratios, and oxygen consumption will be needed to determine whether greater energy production in smaller cells supports their faster growth.

Taken together, our findings identify growth rate adjustment as a principal mechanism of size homeostasis in mouse and human ESCs and reveal that natural size variation is associated with coordinated differences in biosynthetic activity, mitochondrial content, pluripotency factor concentration and differentiation propensity. Cell size therefore acts as a cell-intrinsic determinant of the well-known functional heterogeneity of ESC populations, which can potentially be manipulated to optimize cell differentiation protocols or enhance pluripotency. Our observations also suggest that size homeostasis may help preserve the optimal molecular composition of ESCs that supports rapid proliferation and self-renewal, while limiting physiological variation that could bias responses to developmental cues. Our work provides a framework for further molecular investigation of size regulation in ESCs and for exploring cell size as a means of maintaining pluripotency and directing differentiation with potential applications in regenerative medicine.

**Figure S1.**
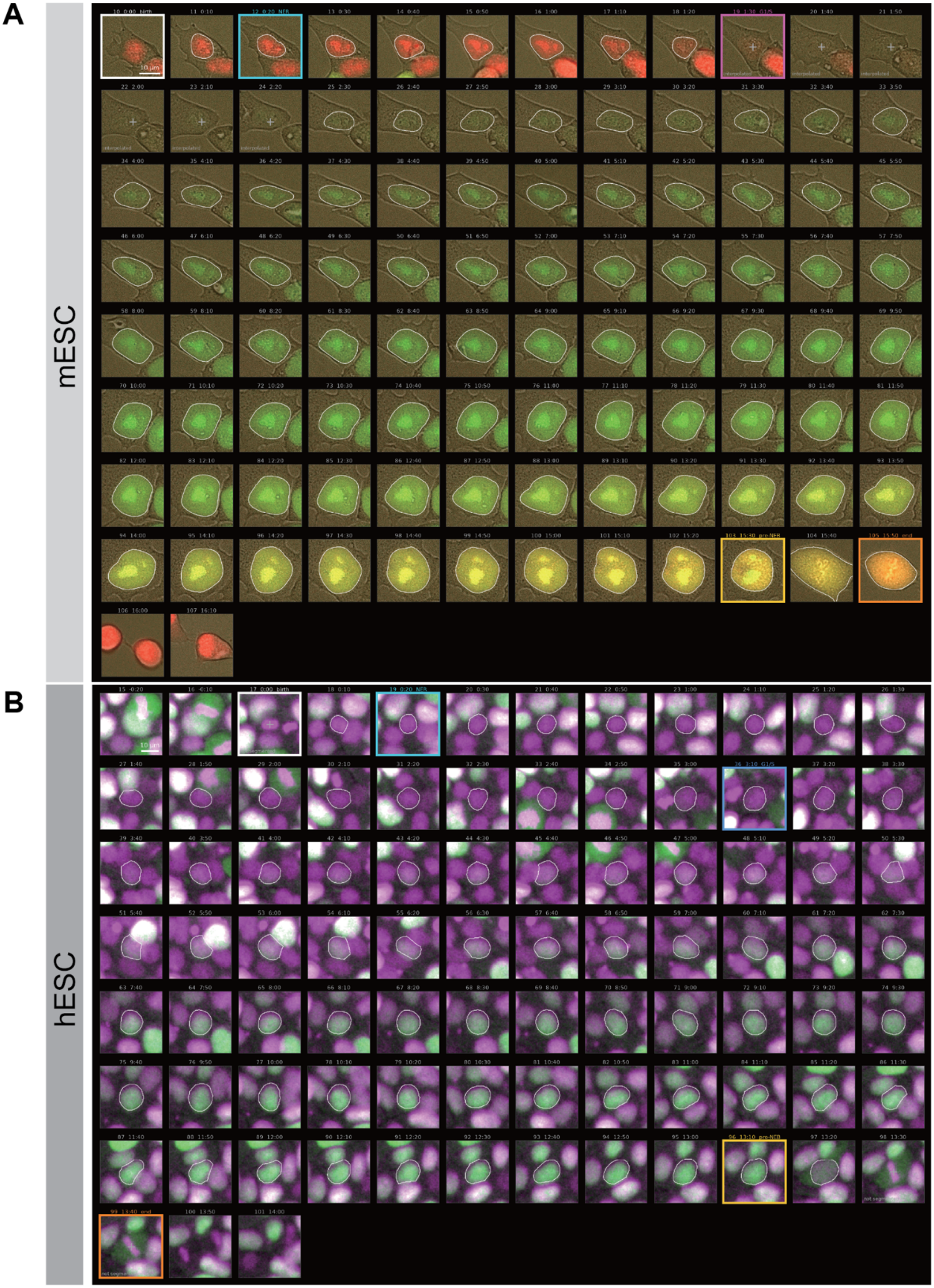
Nuclear segmentation and tracking of mESCs and hESCs across the cell cycle, related to Figure 1. (A, B) Consecutive frames from time-lapse recordings of a tFucci(CA)5 mESC (A) and a FUCCI hESC labeled with SPY650-DNA (B). SPY650-DNA staining is shown in magenta. White contours outline the tracked nucleus. Crosses mark estimated positions when a contour is unavailable. Colored borders mark birth, nuclear envelope reformation, the G1/S transition, the last frame before nuclear envelope breakdown and the last frame before daughter separation. Frame interval, 10 min. Scale bars, 10 µm.

**Figure S2.**
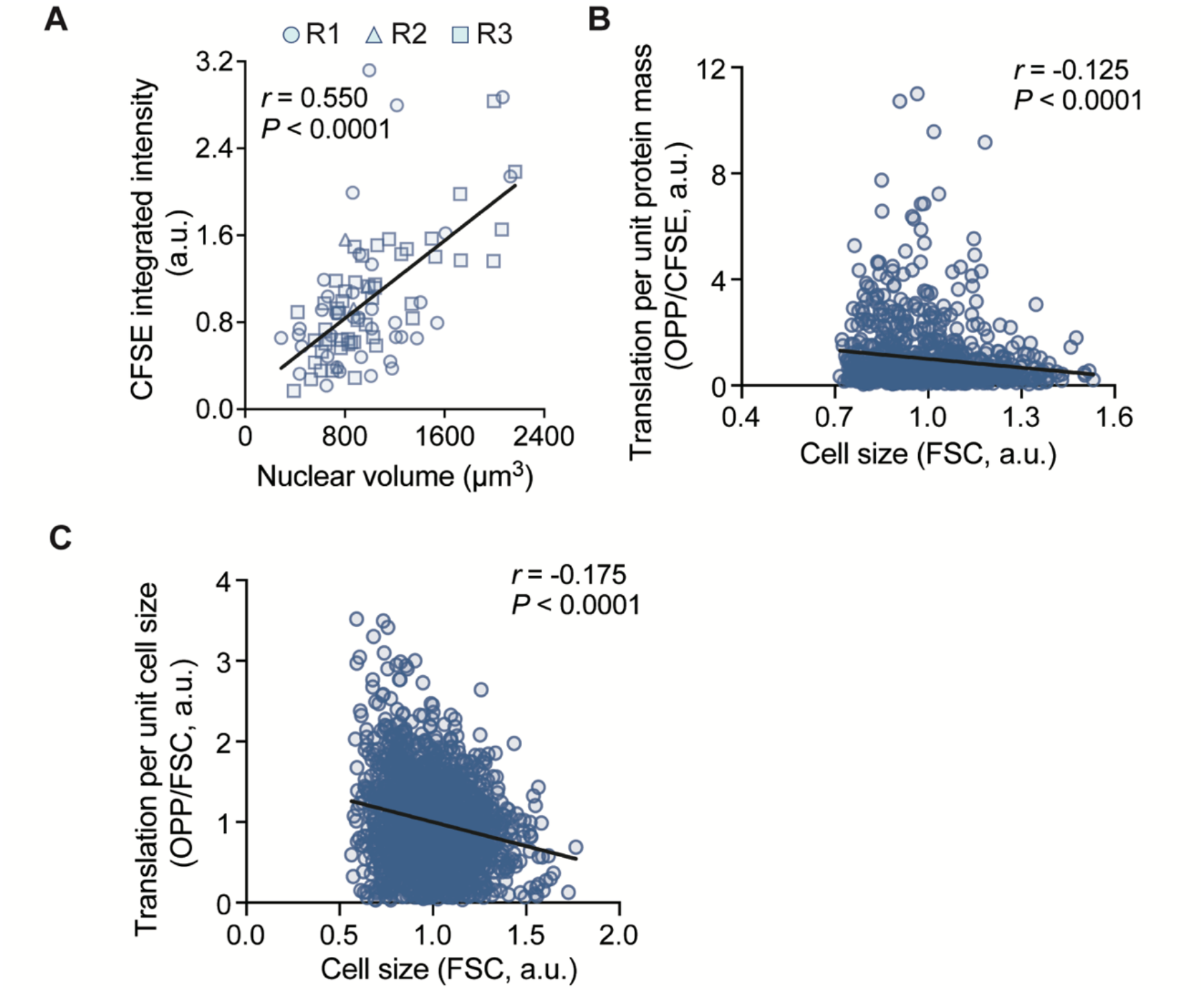
Protein labeling and OPP incorporation in ESCs, related to Figure 2. (A) CFSE staining plotted against nuclear volume, as measured by microscopy in individual mESCs (*n* = 91 cells). Different symbols distinguish three different biological replicates (R1-3). The line shows a linear fit, and *r* denotes Spearman’s correlation coefficient. (B, C) Single-cell measurements of protein synthesis rate per unit protein mass in untreated G1 mESCs (B; OPP/CFSE) and per unit cell size in untreated G1 hESCs (C; OPP/FSC), plotted against cell size (FSC). Each point represents one cell. Lines show linear fits.

**Figure S3.**
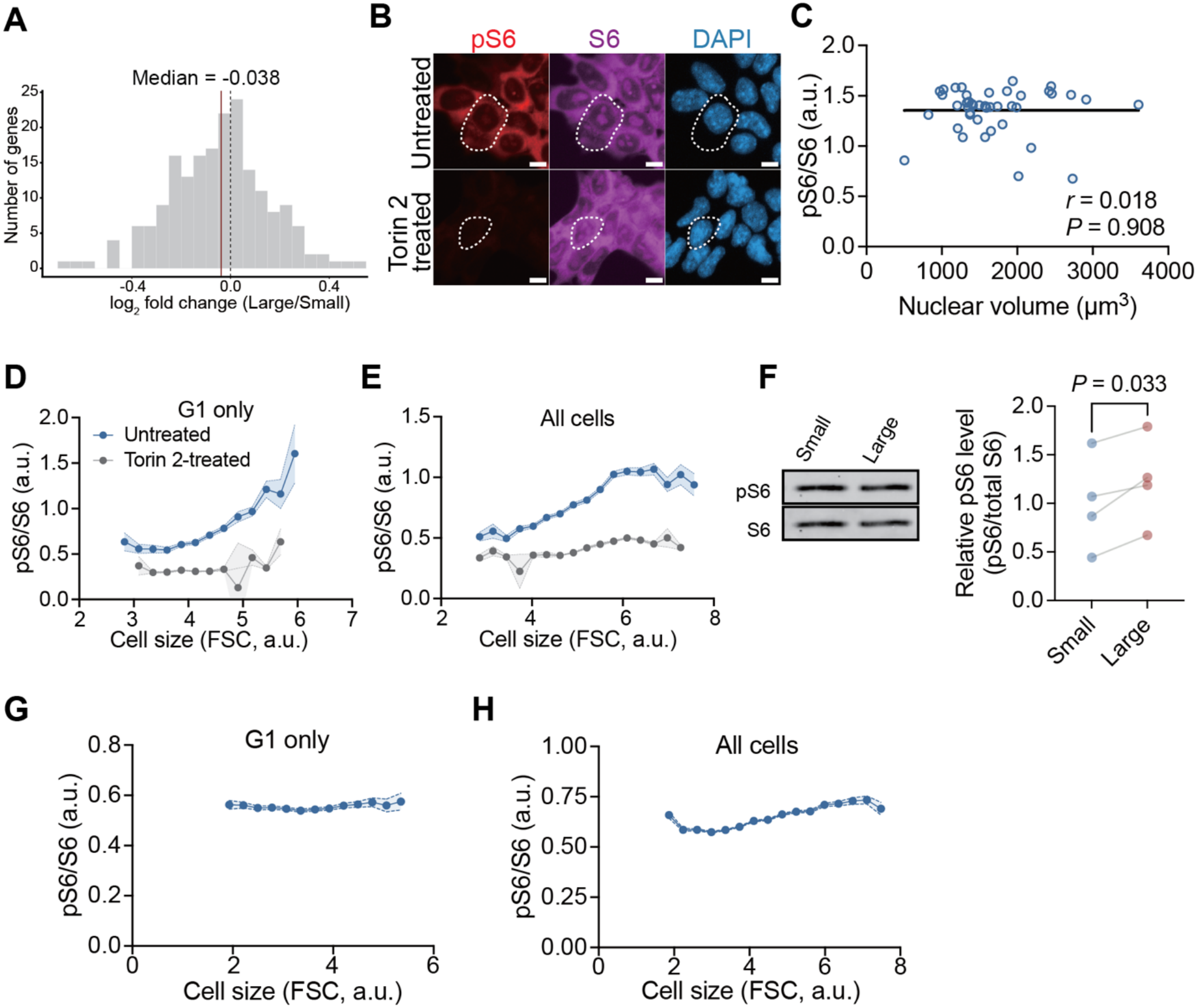
mTORC1 activity does not decrease with ESC size, related to Figure 2. (A) Distribution of DESeq2 log_2_ fold changes (large/small G1 mESCs, five paired sorts) for 191 genes in the Hallmark mTORC1 signaling gene set. The solid line marks the median, and the dashed line marks zero. (B) Phosphorylated S6 (pS6), total S6 and DAPI staining in untreated and Torin 2-treated mESCs. Dotted outlines mark individual cells. Scale bars, 10 µm. (C) pS6/S6 fluorescence ratio plotted against nuclear volume, as measured by microscopy in untreated mESCs (*n* = 42 cells from five different fields of view). Each point represents one cell. The line shows a linear fit, and *r* denotes Spearman’s correlation coefficient. (D and E) pS6/S6 plotted against cell size (forward scatter) in untreated and Torin 2-treated mESCs, as measured by flow cytometry in G1 cells (D) and across all cell-cycle stages (E). At least 18,000 G1 cells and 60,000 cells across all stages were analyzed per replicate. (F) Representative immunoblots and pS6/S6 band-intensity ratios in small and large G1 mESCs. Lines connect samples from the same sort. n = 4 biological replicates, compared using two-sided paired *t* test. (G, H) pS6/S6 plotted against cell size (forward scatter, FSC) in G1-phase hESCs (G) and across all cell-cycle stages (H), measured by flow cytometry. At least 1,800 G1 hESCs and 6,900 hESCs across all stages were analyzed per replicate. In (D), (E), (G) and (H), the data were binned by cell size, and the plotted points and shaded areas show the means ± SEM for each cell size bin. Flow cytometry was performed in three biological replicates.

**Figure S4.**
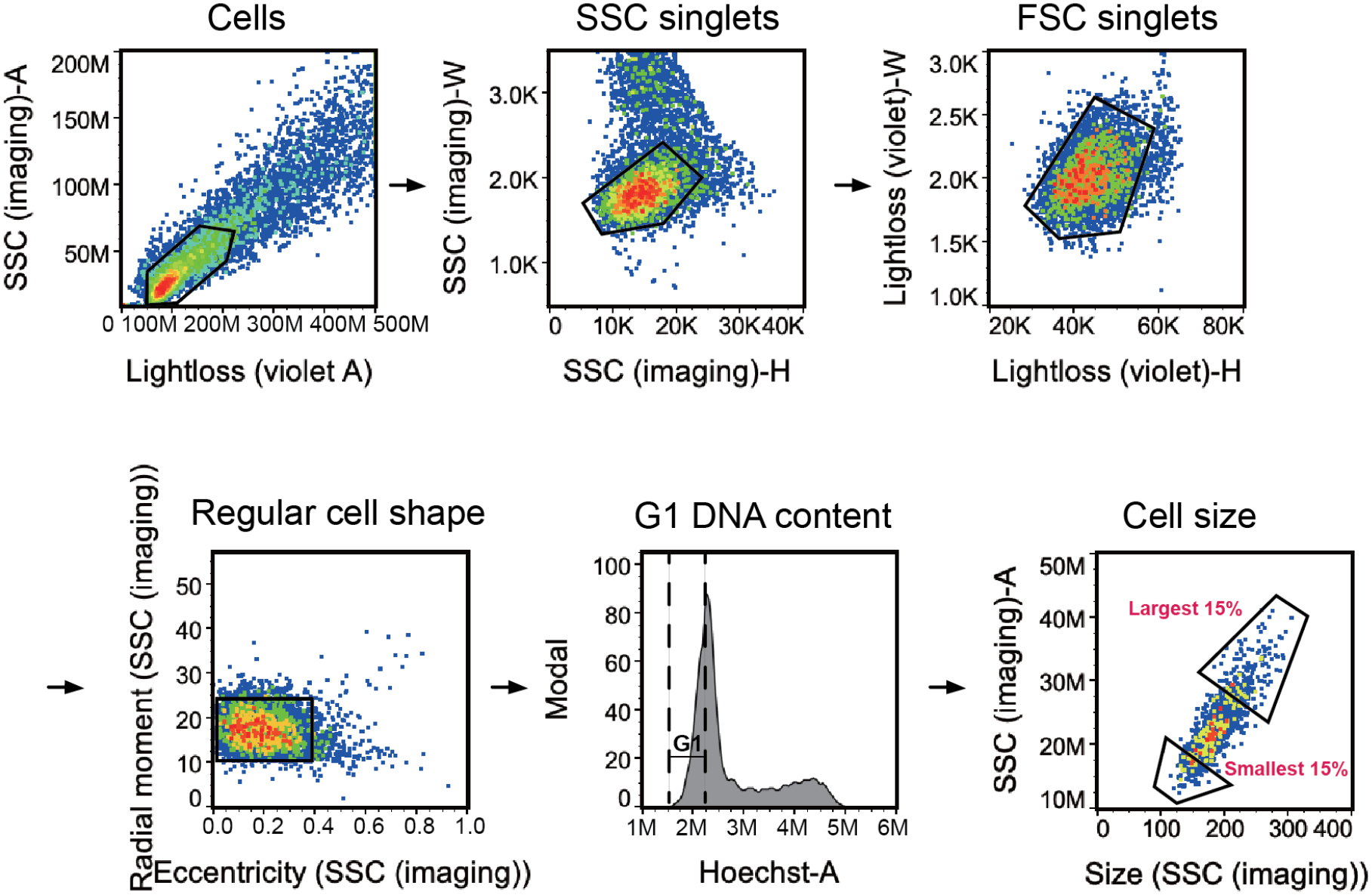
Gating strategy used for size-based sorting of G1 mESCs, related to Figures 3 **and 7**. Cells were gated sequentially on the BD FACSDiscover S8 image-enabled cell sorter as follows. Side scatter (SSC), light-loss and image-based measurements identified regular-shaped singlet cells. Hoechst fluorescence identified cells with G1 DNA content. The final gate isolated the smallest and largest 15% of G1 mESCs by cell area and side scatter signal (SSC) for bulk RNA-seq, immunoblotting and differentiation assays.

**Figure S5.**
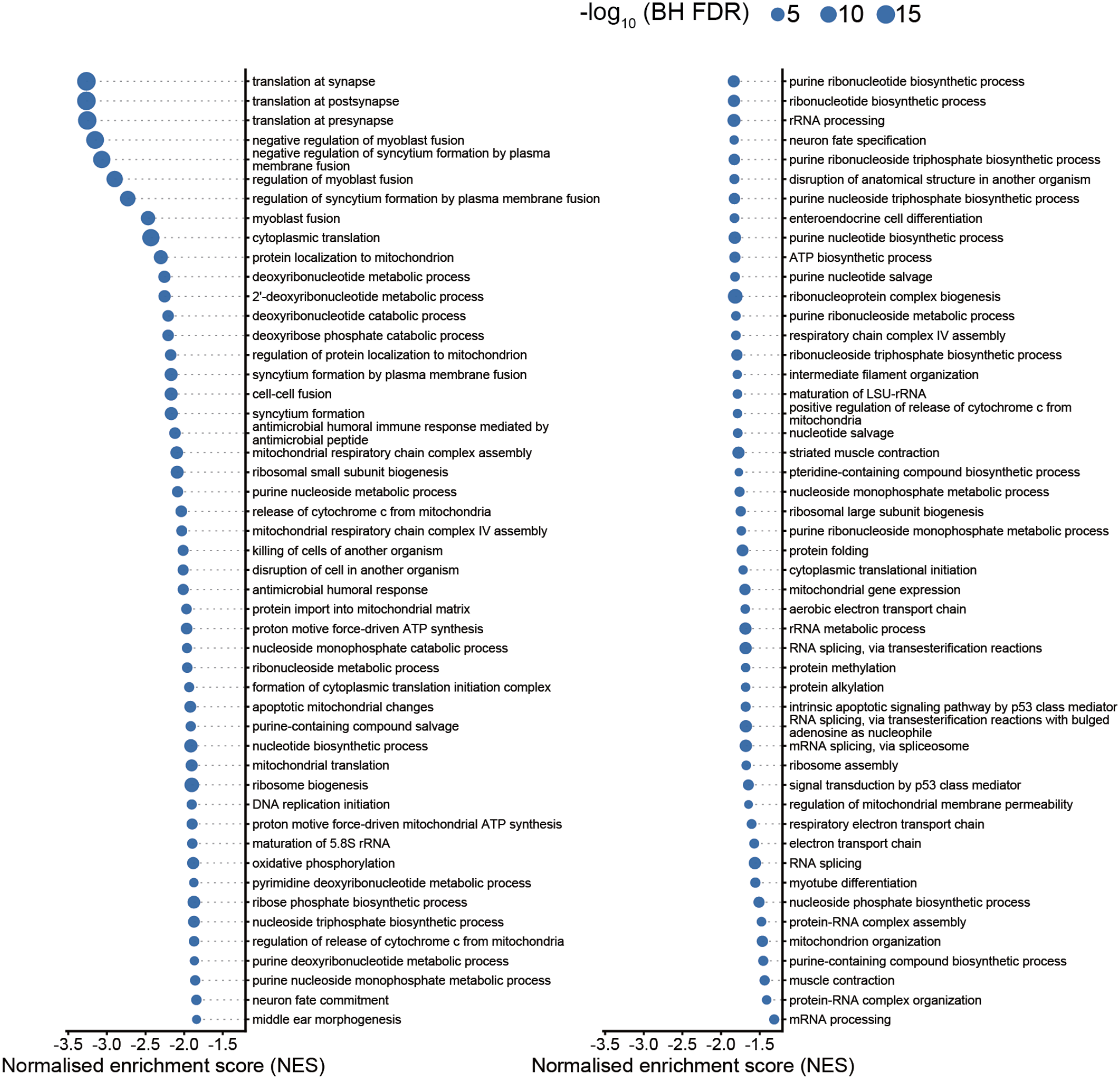
Biological process GO terms enriched among genes whose expression decreases with cell size in G1 mESCs, related to Figure 3. The plot shows all 98 GO biological processes enriched in small G1 mESCs (BH FDR < 0.05, five paired sorts). Terms are ordered from the most negative NES toward zero. Point size reflects −log_10_(BH FDR).

**Figure S6.**
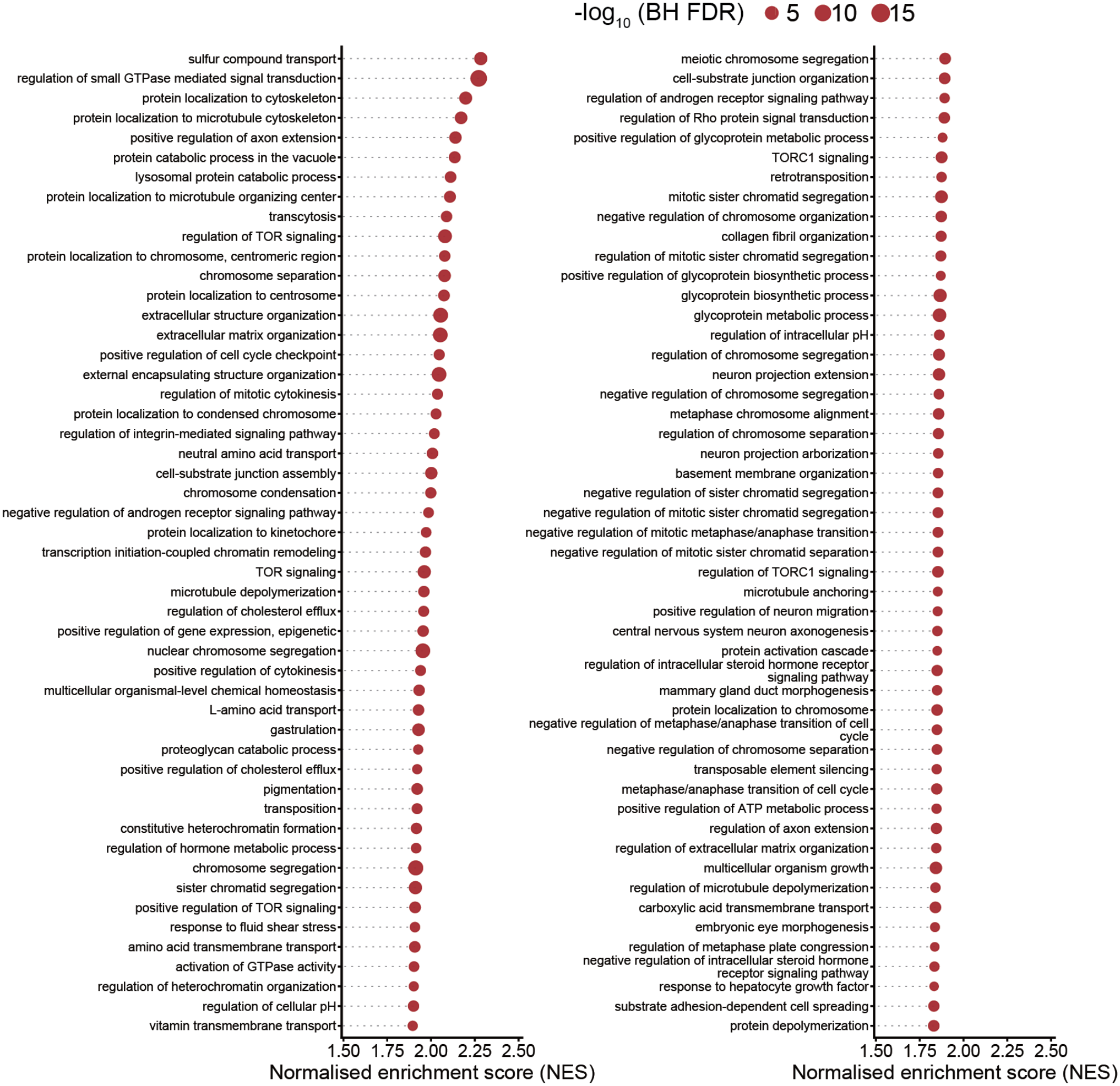
Biological process GO terms enriched among genes whose expression increases with cell size in G1 mESCs, related to Figure 3. Of the 468 GO biological processes enriched in large G1 mESCs (BH FDR < 0.05, five paired sorts), the 100 with the highest positive normalized enrichment scores (NES) are shown in the plot. Terms are ordered by decreasing NES. Point size reflects −log_10_(BH FDR).

**Figure S7.**
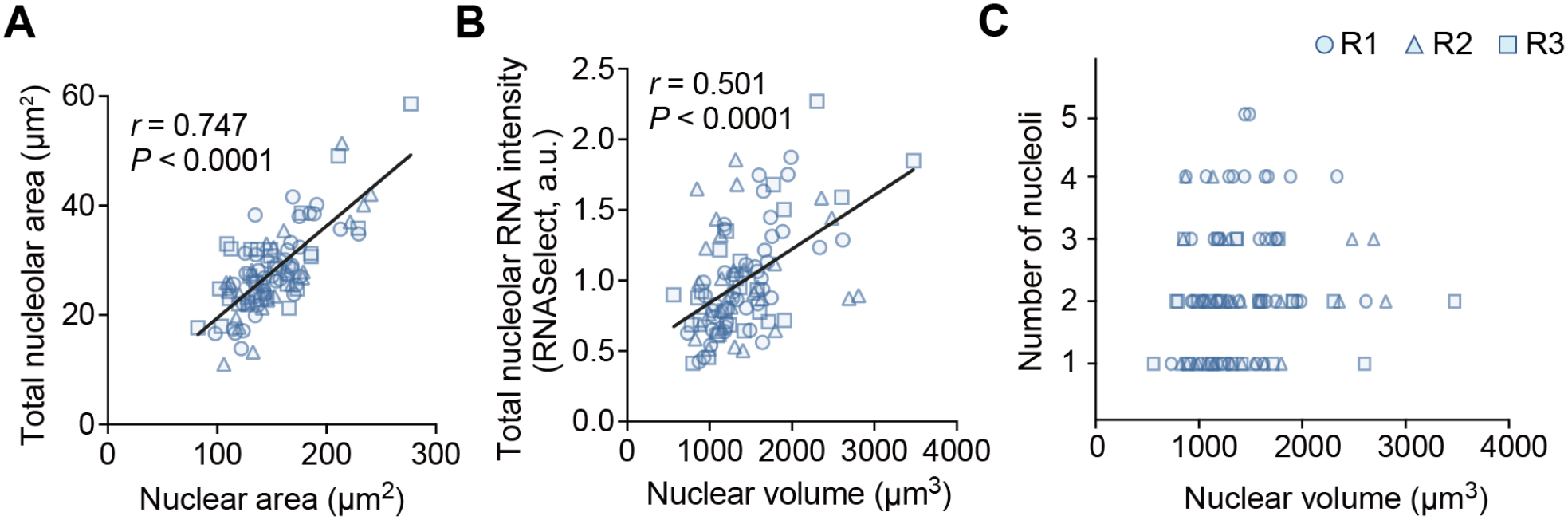
Nucleolar measurements in relation to nuclear volume in mESCs, related to Figure 4. (A) Total nucleolar area per cell plotted against nuclear area. (B) Total nucleolar RNASelect plotted against nuclear volume. In (A) and (B), lines show linear fits, and *r* denotes Pearson’s correlation coefficient. (C) Number of nucleoli per cell versus nuclear volume. Points show individual cells (*n* = 100). Symbols distinguish the three biological replicates (R1-3).

**Figure S8.**
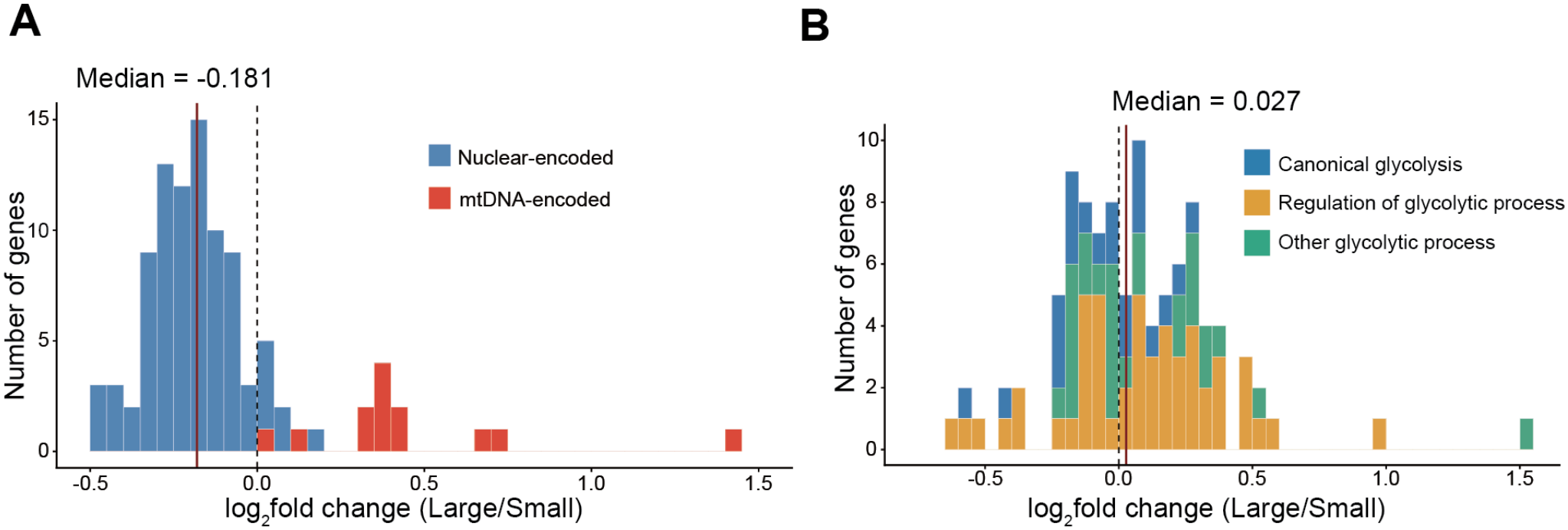
Size-dependent changes in OXPHOS- and glycolysis-related genes’ expression in G1 mESCs, related to Figure 5. (A) Distribution of log_2_ fold changes in normalized transcript counts for the 99 oxidative phosphorylation (OXPHOS) genes shown in Figure 5A. Blue and red bars denote genes encoded by nuclear DNA (86) and mtDNA (13), respectively. (B) Distribution of log_2_ fold changes in normalized transcript counts for 99 genes grouped by GO annotation into canonical glycolysis (21), regulation of glycolysis (51) and other glycolytic processes (27). In (A) and (B), fold changes are unshrunken DESeq2 estimates for large relative to small G1 mESCs from five paired sorts. Solid lines mark the median across all genes in each panel, and dashed lines mark zero.

## Acknowledgments

We thank Kenneth Jones, Yuntao (Wendy) Wang and Siena Ootes for their assistance in optimizing embryonic stem cell maintenance and differentiation protocols; Ludovic Vallier and Ali Shariati for kindly providing the FUCCI-expressing hESC and v6.5 mESC cell lines, respectively. We thank Shuyuan Zhang, Jan Skotheim, and all members of the Zatulovskiy lab for valuable discussions and feedback on this project. Image-enabled cell sorting and flow cytometry analyses for this project were performed in the Flow cytometry facility at the School of Biological Sciences, University of Cambridge. We thank the facility staff for their support and assistance in this work. This work was supported by the Medical Research Council (MR/X020290/1 Career Development Award to E.Z.).

## Author contributions

Conceptualization: E.Z.; data curation: R.S.; formal analysis: R.S.; funding acquisition: E.Z.; investigation: R.S. and E.Z.; methodology: R.S. and E.Z.; project administration: E.Z.; resources: E.Z.; supervision: E.Z.; validation: R.S. and E.Z.; visualization: R.S.; writing – original draft: R.S. and E.Z.; writing – review & editing: R.S. and E.Z.

## STAR Methods

### KEY RESOURCES TABLE

| **REAGENT or RESOURCE** | **SOURCE** | **IDENTIFIER** |
|---|---|---|
| **Antibodies** |  |  |
| Rat anti-α-tubulin, 1:1,000 | Abcam | Cat#ab6160; RRID: AB_305328; clone YL1/2 |
| Rabbit anti-phospho-S6 (Ser240/244), 1:800 | Cell Signaling Technology | Cat#5364S; RRID: AB_10694233; clone D68F8 |
| Mouse anti-ribosomal protein S6, 1:67 | Cell Signaling Technology | Cat#2317S; RRID: AB_2238583; clone 54D2 |
| Mouse anti-OCT3/4, 1:200 | Santa Cruz Biotechnology | Cat#sc-5279; RRID: AB_628051; clone C-10 |
| Rabbit anti-NANOG, 1:200 | Cell Signaling Technology | Cat#8822S; RRID: AB_11217637; clone D2A3 |
| Goat anti-SOX1, 1:200 | R&D Systems (Bio-Techne) | Cat#AF3369; RRID: AB_2239879 |
| Goat anti-mouse IgG, Alexa Fluor 405, 1:500 | Invitrogen | Cat#A31553; RRID: AB_221604 |
| Goat anti-rat IgG, Alexa Fluor 488, 1:500 | Invitrogen | Cat#A11006; RRID: AB_2534074 |
| Donkey anti-goat IgG, Alexa Fluor 488, 1:500 | Invitrogen | Cat#A11055; RRID: AB_2534102 |
| Donkey anti-rabbit IgG, Alexa Fluor 568, 1:500 | Invitrogen | Cat#A10042; RRID: AB_2534017 |
| Donkey anti-mouse IgG, Alexa Fluor 647, 1:500 | Invitrogen | Cat#A31571; RRID: AB_162542 |
| Goat anti-rabbit IgG, Alexa Fluor 647, 1:500 | Invitrogen | Cat#A21244; RRID: AB_2535812 |
| Goat anti-mouse IgG, IRDye 680LT, 1:10,000 | LI-COR Biosciences | Cat#926-68020;<br>RRID: AB_10706161 |
| Goat anti-rabbit IgG, IRDye 800CW, 1:10,000 | LI-COR Biosciences | Cat#926-32211;<br>RRID: AB_621843 |
| Goat anti-rat IgG, IRDye 800CW, 1:10,000 | LI-COR Biosciences | Cat#926-32219;<br>RRID: AB_1850025 |
| **Chemicals, peptides, and recombinant proteins** |  |  |
| Gelatin, type A, from porcine skin | Sigma-Aldrich | Cat#G1890 |
| DMEM, high glucose, GlutaMAX | Gibco | Cat#61965-026 |
| Fetal bovine serum, qualified | Gibco | Cat#10270-106 |
| Mouse LIF (leukocyte inhibitory factor) | Marko Hyvönen laboratory, University of Cambridge | UniProt: P09056 |
| Trypsin–EDTA, 0.05% | Gibco | Cat#25300-054 |
| Blasticidin S hydrochloride | Gibco | Cat#A11139-02 |
| mTeSR Plus basal medium | STEMCELL Technologies | Cat#100-0274 |
| mTeSR Plus 5× supplement | STEMCELL Technologies | Cat#100-0275 |
| Matrigel matrix, hESC-qualified | Corning | Cat#354277 |
| DMEM/F-12 with 15 mM HEPES | STEMCELL Technologies | Cat#36254 |
| Penicillin–streptomycin for hESC culture | Sigma-Aldrich (Merck) | Cat#P4333 |
| Geneticin (G418) | Gibco | Cat#10131-035 |
| Puromycin dihydrochloride | Gibco | Cat#A11138-03 |
| ReLeSR | STEMCELL Technologies | Cat#100-0483 |
| Y-27632 dihydrochloride | STEMCELL Technologies | Cat#72304 |
| All-trans-retinoic acid (RA) | MedChemExpress | Cat#HY-14649 |
| Cycloheximide | Cayman Chemical | Cat#14126 |
| Torin 2 | Selleck Chemicals | Cat#S2817 |
| SPY650-DNA | Spirochrome | Cat#SC501 |
| Hoechst 33342 | Thermo Scientific | Cat#62249 |
| DAPI dilactate | Invitrogen | Cat#D3571 |
| Wheat germ agglutinin (WGA), Alexa Fluor 647 conjugate | Invitrogen | Cat#W32466 |
| SYTO RNASelect Green fluorescent cell stain | Invitrogen | Cat#S32703 |
| Tetramethylrhodamine methyl ester (TMRM) perchlorate | TargetMol | Cat#T17109 |
| MitoTracker Green FM | MedChemExpress | Cat#HY-135056 |
| Carbonyl cyanide 4-(trifluoromethoxy)phenylhydrazone (FCCP) | MedChemExpress | Cat#HY-100410 |
| Formaldehyde, 16% methanol-free stock for OPP staining | Thermo Scientific | Cat#28908 |
| Protease inhibitor cocktail | Sigma-Aldrich | Cat#P8340 |
| Phosphatase inhibitor cocktail II | Millipore | Cat#524625 |
| ISOTON II diluent | Beckman Coulter | ISOTON II |
| **Critical commercial assays** |  |  |
| CellTrace CFSE Cell Proliferation Kit | Invitrogen | Cat#C34554 |
| Click-iT Plus OPP Alexa Fluor 647 Protein Synthesis Assay Kit | Invitrogen | Cat#C10458 |
| Direct-zol RNA Microprep Kit | Zymo Research | Cat#R2060 |
| **Deposited data** |  |  |
| RNA-seq reads and gene counts from five paired sorts of small and large G1 mESCs | This paper | GEO: GSE361857 |
| Mouse reference genome and gene annotation (GRCm39) | GENCODE | GENCODE release M38 |
| Mouse Genome Informatics (MGI) identifiers for Ensembl–Entrez comparisons | Mouse Genome Informatics | www.informatics.jax.org |
| Mouse MitoCarta3.0 gene inventory and pathway annotations | Broad Institute, (Rath et al., 2021) | Mouse MitoCarta3.0 |
| Mouse Molecular Signatures Database (MSigDB), release 2026.1.Mm | Broad Institute and UC San Diego | MSigDB 2026.1.Mm; mouse gene sets |
| **Experimental models: Cell lines** |  |  |
| Mouse: v6.5 embryonic stem cells, wild type (male) | Ali Shariati, University of California, Santa Cruz | RRID: CVCL_C865 |
| Mouse: v6.5 embryonic stem cells expressing tFucci(CA)5 (male) | This paper | RRID: CVCL_C865 |
| Human: H9 (WA09) embryonic stem cells expressing FUCCI reporter (mKO2–CDT1 and mAG–Geminin) (female) | Ludovic Vallier, (Pauklin & Vallier, 2013) | RRID: CVCL_9773 |
| **Recombinant DNA** |  |  |
| tFucci(CA)5pPBbsr2 | Michiyuki Matsuda, (Matsuda et al., 2023) | RRID: Addgene_197351 |
| **Software and algorithms** |  |  |
| Cellpose-SAM (Cellpose 4.2.1.1, model cpsam_v2) for FUCCI nuclear segmentation | (Pachitariu, Rariden & Stringer, 2025) | github.com/MouseLand/cellpose |
| LapTrack 0.17.1 | (Fukai & Kawaguchi, 2023) | pypi.org/project/laptrack |
| Fiji (ImageJ 1.54p) | (Schindelin et al., 2012)<sup>23/12/2026 13:39:00</sup> | RRID: SCR_002285;<br>fiji.sc |
| Python 3.13.3 (FUCCI tracking) and 3.15.2 (RNA-seq preprocessing) | Python Software Foundation | RRID: SCR_008394;<br>python.org |
| GraphPad Prism 10.4.2 | GraphPad Software | RRID: SCR_002798;<br>graphpad.com |
| Microsoft Excel 16.89.1 | Microsoft | RRID: SCR_016137;<br>Microsoft Excel |
| R 4.6.2 for RNA-seq analysis | R Foundation for Statistical Computing | RRID: SCR_001905;<br>r-project.org |
| fastp 1.4.0 | (Chen et al., 2018) | RRID: SCR_016962;<br>github.com/OpenGene/fastp |
| HISAT2 2.2.3 | (Kim et al., 2019) | RRID: SCR_015530;<br>daehwankimlab.github.io/hisat2 |
| SAMtools 1.25 | (Danecek et al., 2021) | RRID: SCR_002105;<br>github.com/samtools/samtools |
| featureCounts 2.1.1 (Subread) | (Liao, Smyth & Shi, 2014) | RRID: SCR_012919;<br>subread.sourceforge.net |
| DESeq2 1.52.0 (differential expression) | (Love, Huber & Anders, 2014) | 10.18129/B9.bioc.DESeq2 |
| org.Mm.eg.db 3.23.0 (Ensembl–Entrez mappings and GO gene memberships, including inherited annotations (GOALL)) | Bioconductor | 10.18129/B9.bioc.org.Mm.eg.db |
| GO.db 3.23.1 (GO identifiers and term names) | Bioconductor | 10.18129/B9.bioc.GO.db |
| fgsea 1.38.0 (preranked enrichment analysis) | (Korotkevich, Sukhov & Sergushichev, 2019) | 10.18129/B9.bioc.fgsea |
| edgeR 4.10.7 (TMM normalisation) | (Robinson, McCarthy & Smyth, 2010) | 10.18129/B9.bioc.edgeR |
| limma 3.68.5 (voom and CAMERA) | (Ritchie et al., 2015) | 10.18129/B9.bioc.limma |
| Adobe Illustrator 29.7.1 | Adobe | RRID: SCR_010279;<br>Adobe Illustrator |
| BioRender | BioRender | RRID: SCR_018361;<br>biorender.com |
| **Other** |  |  |
| µ-Slide 4 Well, ibiTreat | ibidi | Cat#80426 |
| Inverted microscope with Axiocam 820 camera and 10× and 20× objectives | ZEISS | Axio Observer 7 |
| Attune NxT flow cytometer (405, 488, 561 and 637 nm) | Invitrogen | Cat#A24858 |
| Image-enabled cell sorter with a 100-µm nozzle | BD Biosciences | FACSDiscover S8 |
| Coulter counter for cell volume measurements | Beckman Coulter | Multisizer 4e |
| Infrared imaging system | LI-COR Biosciences | Odyssey CLx |
| Unstranded poly(A)-selected RNA library preparation and paired-end sequencing | Novogene | Illumina NovaSeq X Plus, 2 × 150 bp |

#### Experimental models

##### Mouse embryonic stem cells

Male v6.5 mouse embryonic stem cells (mESCs, RRID CVCL_C865) were kindly provided by Ali Shariati (University of California, Santa Cruz). Cells were cultured at 37 °C in 5% CO₂. Plates were coated with 0.1% gelatin in DPBS for 30 min at 37 °C. Serum/LIF medium comprised DMEM GlutaMAX, 15% ES-qualified fetal bovine serum, 1% each of MEM non-essential amino acids, sodium pyruvate and penicillin–streptomycin, 100 µM 2-mercaptoethanol and 10 ng/mL mouse LIF. Medium was sterile-filtered and replaced daily. At 80% confluence, cells were washed with DPBS, dissociated with 0.05% trypsin–EDTA for 3 min at 37 °C and reseeded at 5,000–10,000 cells/cm². We used FUCCI-expressing mESCs for time-lapse imaging and wild-type mESCs for fluorescent staining experiments. Cells transfected with tFucci(CA)5pPBbsr2 (the plasmid is a gift from Michiyuki Matsuda, Addgene #197351) were maintained with 3 µg/mL blasticidin S.

##### Human embryonic stem cells

Female H9 human embryonic stem cells (hESCs, RRID CVCL_9773) expressing the FUCCI reporter (mKO2–CDT1 and mAG–Geminin) were kindly provided by Ludovic Vallier (Pauklin and Vallier, 2013). Cells were maintained at 37 °C and 5% CO₂ in mTeSR Plus supplemented with 1% penicillin–streptomycin, 0.2 mg/mL Geneticin and 1 µg/mL puromycin. Culture plates were coated overnight at 37 °C with hESC-qualified Matrigel diluted in cold DMEM/F-12 containing 15 mM HEPES. Cells were passaged every 5 days with ReLeSR and replated with 10 µM Y-27632 for 24 h.

#### Method details

##### Time-lapse microscopy

###### Movie acquisition

Prior to time-lapse image acquisition, mESCs and hESCs were seeded overnight in gelatin-coated (mESCs) or Matrigel-coated (hESCs) four-well chambered coverslips (ibidi, Germany). After this, the medium was replaced and Y-27632 was withdrawn from hESC cultures. hESC nuclei were labeled with SPY650-DNA for 1 h at 37 °C. Cells were equilibrated in fresh medium for 1 h at 37 °C and 5% CO₂ in the microscope chamber prior to the imaging.

Images were acquired every 10 min on a ZEISS Axio Observer 7 with an Axiocam 820 camera and a 20× (mESC) or 10× (hESC) objective. Illumination and exposure were 10% and 10 ms for brightfield, 40% and 150 ms for EGFP and AF647, and 40% and 300 ms for mCherry. We processed 16 mESC and 15 hESC fields across three experiments per species.

###### Nuclear segmentation and tracking

We segmented nuclei with Cellpose-SAM (Pachitariu, Rariden & Stringer, 2025) and linked them with LapTrack (Fukai & Kawaguchi, 2023). In mESCs, we corrected red and green FUCCI images for background, normalized each channel per movie and subtracted residual background from their pixelwise maximum. For segmentation, we set negative values to zero and took the square root of each pixel intensity in all three images. Tracking used position and FUCCI color, with brightfield images bridging gaps near G1/S.

For hESCs, we segmented SPY650-DNA images and used green FUCCI fluorescence to resolve merged nuclei. We excluded dye aggregates with DNA intensity ≥8 times the frame median for nuclei ≥80 µm², or ≥5 times this median for objects <80 µm² with normalized green intensity <0.10. Linking used local motion, nuclear area and relative DNA and green signals. Signal continuity helped resolve track crossings (Downey et al., 2011).

We detected mESC divisions when a green mother cell gave rise to smaller daughters with weak green fluorescence. In hESCs, green signal redistribution at nuclear envelope breakdown (NEB) and chromatin condensation marked mitosis.

###### Cell-cycle landmarks and quality control

Birth marked daughter cell separation. In mESCs, the minimum FUCCI intensity between daughters had to fall below 60% of the dimmer daughter’s median and stay below 75% in the next frame if measurable. Otherwise, we used the first daughter outline. In hESCs, green fluorescence at the division site fell below 35% of its peak or below twice the noise level. Chromatin separation defined birth if the signal was unmeasurable or fell more than two frames later.

For mESC nuclear envelope reformation (NER), we used the first frame ≥20 min after birth when the ratio of red signal within 4 µm to that within 7 µm of the nuclear centre rose by <3% in the next frame. If unresolved, we used 20 min. In hESCs, we used the first frame within 80 min of birth with an area of 85%–125% of the median over the next four frames (≥2 measurements) and no observed expansion >15% in the next frame.

In mESCs, G1/S was the last frame with red fluorescence ≥10% of the early G1 peak before two successive measurements below this threshold. If red fluorescence had already faded at NER, we used the NER frame. In hESCs, G1/S was the first of three successive measurements in which green fluorescence rose above baseline by ≥10% of the G1-to-G2 increase and ≥3 times the frame-to-frame noise. We identified the last pre-NEB frame primarily from interphase nuclear texture in mESCs. In hESCs, it preceded a sustained fall in localisation-weighted nuclear green fluorescence below 60% of its G2 level.

We measured G1 from birth to G1/S, S/G2 from G1/S to the last pre-NEB frame, and mitosis from that frame to the last frame before daughter separation. Total cycle duration spanned birth to the last frame before the next division.

We excluded tracks with missing or misordered landmarks, tracking errors or unreliable outlines, including truncated hESC nuclei. We accepted cell cycles of 8–30 h in mESCs and 9–30 h in hESCs, with mitotic durations of 10–120 and 20–90 min, respectively.

###### Nuclear growth and sister-cell comparisons

For automated tracks in both species, we averaged projected nuclear areas over three frames starting at NER, two ending at G1/S and three immediately preceding NEB. We used all available measurements in each window. The first two windows could overlap.

For the 38 manually tracked hESC sister pairs, we averaged nuclear area over two frames immediately after G1 onset and, separately, over two frames immediately before NEB. Assuming spherical nuclei, we converted each mean area A (µm²) to volume V and calculated the absolute growth rate g and growth rate per unit initial volume g′.

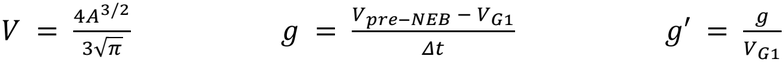

We expressed V in µm³, g in µm³/h and g′ in h⁻¹. For automated tracks, Δt was the interval from NER to the last pre-NEB frame, calculated in hours by dividing the frame difference by six. For manual tracks, Δt spanned the early G1 and pre-NEB measurements. We ranked sisters within each pair by initial nuclear volume.

#### Immunofluorescence microscopy

Cells were fixed in 4% paraformaldehyde for 20 min at room temperature. After three 5-min washes, cells were incubated with 100 mM glycine and 0.3% Triton X-100 for 30 min and blocked in 1% BSA and 0.1% Tween 20 for 1 h at room temperature. Primary antibodies were applied overnight at 4 °C. After three 5-min washes, cells were incubated with fluorescently labeled secondary antibodies for 90 min at room temperature, counterstained with 1 µg/mL DAPI and washed three times before imaging. For the pS6 negative control, mESCs received 50 nM Torin 2 for 1 h at 37 °C before fixation.

#### Cell surface and nucleolar staining for fluorescence microscopy

For total protein, cell volume and nuclear volume measurements in rounded detached cells, adherent mESCs were first co-stained with Hoechst 33342 (1:2,000) and either wheat germ agglutinin (WGA, 1:2,000) for 10 min or CellTrace CFSE (1:1,000) for 20 min. The cells were then washed, trypsinized for 3 min, collected in serum-containing medium, filtered through a strainer and placed on microscopy slides for imaging. For nucleolar RNA imaging, cells were fixed in methanol at −20 °C for 10 min and stained at room temperature sequentially with RNASelect (1:5,000) for 20 min and Hoechst 33342 (1:2,000) for 10 min, with two PBS washes after each step.

#### Protein synthesis assay

Cells received 10 µM O-propargyl-puromycin (OPP) for 30 min at 37 °C in serum/LIF medium (mESCs) or mTeSR Plus (hESCs). OPP incorporation was measured by flow cytometry in both species and by microscopy in mESCs following the OPP detection protocol defined by the manufacturer. Where indicated, mESCs received 100 µg/mL cycloheximide (CHX) for 30 min before and throughout the pulse.

For flow cytometry, we dissociated mESCs with trypsin–EDTA and hESCs with ReLeSR. We labeled mESCs with 5 µM CFSE in PBS at 37 °C for 20 min and quenched labeling with an equal volume of medium.

We fixed cells in 3.7% formaldehyde and permeabilized them with 0.5% Triton X-100 in PBS, each for 15 min at room temperature. We detected incorporated OPP using the Click-iT Plus OPP Alexa Fluor 647 kit for 30 min at room temperature in the dark, rinsed the cells and counterstained with DAPI (1:1,000). For microscopy, we applied DAPI for 15 min at room temperature and imaged mESCs on the Axio Observer 7 using brightfield (10%, 10 ms), EGFP (30%, 20 ms), AF647 (10%, 10 ms) and DAPI (2%, 8 ms) channels.

#### Flow cytometry

##### Intracellular antibody staining

At 80% confluence, mESCs were fixed in 3% formaldehyde for 10 min at 37 °C, chilled for 3 min on ice and gently mixed with 100% ice-cold methanol to a final concentration of 90%. After 30 min on ice and overnight storage at −20 °C, cells were pelleted at 400 × g for 10 min and blocked in 3% BSA in DPBS for 1 h. Sequential primary and secondary antibody incubations lasted 1 h and 45 min, respectively, at 37 °C, with washes in DPBS containing 1% BSA and 0.05% Tween 20 after each incubation.

For hESC pS6 and total S6 staining, negative control cultures received 50 nM Torin 2 for 1 h before dissociation to induce S6 dephosphorylation. At room temperature, we fixed cells in 4% formaldehyde for 20 min, washed them three times in PBS and permeabilized them in 0.3% Triton X-100 and 100 mM glycine in PBS for 30 min. We blocked cells in 3% BSA in PBS, then incubated them with anti-pS6 (1:800) and anti-S6 (1:67) antibodies, washed and incubated with anti-rabbit Alexa Fluor 647 and anti-mouse Alexa Fluor 405 (both 1:500) secondary antibodies. Blocking and each antibody incubation lasted 1 h at 37 °C. We washed cells in PBS containing 1% BSA and Tween 20 after each antibody incubation.

##### Live-cell staining with fluorescent dyes

For mitochondrial assays, live mESCs were incubated for 20 min in PBS with 5 µM CFSE or in dye-free serum medium. Both samples were pelleted and resuspended for 30 min in serum medium with 50 nM TMRM and 10 µM Hoechst 33342. Cells without CFSE also received 200 nM MitoTracker Green FM. Both incubations were at 37 °C with mixing every 10 min. Cells were then placed on ice. For depolarization control, mESCs received 10 µM FCCP for 30 min at 37 °C.

##### Flow cytometry data acquisition and analysis

We acquired data on an Attune NxT at 100 µL/min flow rate, using unstained and single-stained controls for compensation. Forward and side scatter gating excluded cell debris. We gated singlet cells by scatter pulse area, height and width and analyzed either all singlets or those with G1 DNA content, as determined by the Hoechst DNA staining in live cells and by DAPI staining in fixed cells.

We used forward scatter area (FSC-A) as a proxy for cell size (for brevity, referred to simply as “FSC” in the main text). For each immunofluorescence channel requiring background correction, we estimated fluorescence background by linear regression of the background control sample fluorescence against cell size (FSC-A) and subtracted the fitted background value from each cell’s fluorescence according to its FSC-A. As background control sample we used cells stained with secondary antibodies only (without primary antibody incubation). For pS6 background correction in hESCs, we used anti-pS6 stained cells pre-treated with Torin 2 as the background control. Unstained cells were used as background controls for CFSE, OPP, and TMRM staining.

We estimated size-scaling slopes by ordinary least-squares regression of fluorescence intensities against cell size (FSC-A). Slopes, correlations and associated P values were calculated for each marker in each of three biological replicates using all eligible cells, including those outside the plotted range. Equal-width FSC-A bins were used for data binning by size, and fluorescence means ± SEM were plotted for each bin to display the scaling trends.

#### Size-based cell sorting and volume measurements

mESCs were harvested at 80% confluence, stained with 10 µM Hoechst 33342 for 30 min at 37 °C and pelleted at 200 × g for 4 min. Cells were resuspended in Hoechst-containing serum/LIF medium and sorted on a BD FACSDiscover S8 with a 100-µm nozzle. Light loss, scatter and image-based shape gates excluded debris, doublets and irregular cells. Hoechst DNA staining identified G1 cells. The smallest and largest 15% of cells gated jointly by SSC and by image-derived cell area were collected in 1 mL serum/LIF medium at 4 °C.

For post-sort cell volume measurements, 20,000 cells were diluted in 10 mL Isoton II buffer and measured on a Multisizer 4e Coulter counter. For RNA isolation, 300,000 cells per fraction were pelleted and stored at −80 °C. Cells for replating and subsequent differentiation assays were pelleted at 200 × g for 5 min and resuspended in fresh medium. For analysis, we retained volumes ≥300 µm³ in the small fraction and ≥600 µm³ in the large fraction to remove debris, with no upper cutoff. We report the means ± SEM of the median volumes for each fraction across five independent RNA-seq sorts or three differentiation sorts.

#### Differentiation assay

For each differentiation experiment, we sorted 300,000 G1 mESCs per size group and seeded the two fractions separately in the serum medium described above, omitting LIF and adding 1 µM retinoic acid (RA). After 36 h, cells were harvested, fixed and immunostained for NANOG and SOX1 and analyzed by flow cytometry. Unsorted untreated cells served as a reference.

A diagonal gate separated NANOG-high and NANOG-low cells on NANOG versus SOX1 plots. We set the SOX1 threshold where the fluorescence histograms of unsorted, untreated mESCs and sorted, RA-treated mESCs intersected. We classified NANOG-high/SOX1-low cells as pluripotent, NANOG-low/SOX1-high cells as differentiated and the two remaining populations as transitional. We report the mean ± SEM of the percentages in each size group across three independent experiments.

#### Immunoblotting

Equal numbers of sorted small and large G1 mESCs were lysed for 10 min on ice in 20 mM Tris-HCl (pH 8.0), 137 mM NaCl, 2 mM EDTA, 1% Triton X-100, 10% glycerol, 0.5% sodium deoxycholate, protease and phosphatase inhibitors and 1 mM DTT. Lysates were cleared at 14,000 × g for 10 min at 4 °C. Proteins were resolved by SDS-PAGE, transferred to nitrocellulose and blocked in milk in TBST for 1 h. Membranes were incubated with primary antibodies overnight at 4 °C and then washed and incubated with IRDye-labeled secondary antibodies (1:10,000) for 1 h, washed three times, imaged on an Odyssey CLx instrument and quantified in Fiji. OCT4 and pS6 band intensities were divided by α-tubulin and total S6, respectively.

#### RNA isolation and sequencing

Five independent sorts each yielded paired small and large G1 mESC samples. Total RNA was isolated using Direct-zol RNA Microprep and shipped on dry ice to Novogene for sequencing. Novogene prepared unstranded, poly(A)-selected libraries and sequenced 150-bp paired-end reads on an Illumina NovaSeq X Plus, targeting 30 million read pairs per library.

For libraries sequenced across two lanes in separate sequencing runs, FASTQ files were concatenated separately for each mate in the same run order. Following paired-end adapter detection and quality trimming with fastp, reads were aligned to the GRCm39 primary assembly with HISAT2 using GENCODE M38 splice sites. featureCounts v2.1.1 assigned fragments to exons and aggregated counts by gene ID in unstranded mode. Both mates had to align and chimeric fragments were excluded.

#### Differential gene expression

We analyzed RNA-seq data in R 4.6.2 with DESeq2 1.52.0 (Love, Huber & Anders, 2014). We retained 18,238 genes with ≥10 counts in ≥5 of 10 libraries, estimated size factors by the median-of-ratios method and fitted negative binomial models with sort and size fraction as fixed effects. Positive log₂ fold changes indicate higher relative expression in large G1 cells.

After independent filtering, we adjusted two-sided Wald P values using the Benjamini–Hochberg (BH) procedure separately for each analysis at a false discovery rate (FDR) of 0.05.

#### Gene set enrichment and network analysis

We obtained Ensembl–Entrez mappings and Gene Ontology (GO) annotations, including inherited annotations, from org.Mm.eg.db 3.23.0 and GO term names from GO.db 3.23.1. Of 15,118 genes with one-to-one mappings and finite Wald statistics and P values, 76 with discordant Mouse Genome Informatics identifiers were excluded from ranking only. We ranked 15,042 genes by signed Wald statistic and tested 4,534 biological processes (15–500 ranked genes) using fgseaMultilevel (Korotkevich, Sukhov & Sergushichev, 2019) in fgsea 1.38.0 (seed 42, sampleSize 301, nPermSimple 20,000, gseaParam 1, eps 0, nproc 1). BH adjustment covered all tested terms.

We clustered significant terms (FDR <0.05) separately by direction using average linkage and a cut height of 0.9. Distance was one minus the mean of the Jaccard index and overlap coefficient for leading-edge genes. We retained edges at similarity ≥0.30 within modules and to each term’s three nearest external neighbors. The lowest adjusted P value defined the representative term and module rank.

Mouse MitoCarta3.0 was used to define oxidative phosphorylation subunits. Mouse MSigDB 2026.1.Mm and GO annotations defined cytosolic 40S and 60S proteins, cytoplasmic translation factors, the Hallmark mTORC1 signature and glycolysis categories.

We applied TMM normalization (edgeR 4.10.7) and voom weighting (limma 3.68.5) to all retained genes under the paired design. CAMERA separately compared ribosome biogenesis (GO:0042254) and rRNA processing (GO:0006364) with 12,459 genes in neither set. All groups comprised ranked protein-coding genes excluding structural ribosomal and MitoCarta3.0 genes.

#### Quantitative image analysis

We analyzed fluorescence microscopy images in Fiji (Schindelin et al., 2012) and Python. Cellpose was used to segment cells in WGA+Hoechst and CFSE+Hoechst images. The nuclear threshold was set as background plus 30% of the difference between the intracellular 99th percentile of Hoechst intensity and background. We converted areas to volumes as described above. We excluded from analysis poorly stained objects and those touching image borders.

We subtracted mean background pixel intensity multiplied by the measured area from each cell’s integrated fluorescence signal. For single-cell OPP/CFSE and pS6/S6 ratios, we estimated background from five blank regions per field and channel.

In CFSE+Hoechst images, we expanded cell masks by 10 pixels, estimated background 5–10 µm outside the original outline away from neighboring cells, and normalized corrected CFSE fluorescence to the replicate mean.

For nucleoli quantification, we manually outlined nucleoli and used mean extranucleolar RNASelect intensity within each nucleus for a background estimate. For the 100 analyzed cells from three biological replicates, we normalized total nucleolar signal and signal per unit nuclear volume to their respective replicate means.

#### Quantification and statistical analysis

We analyzed data in GraphPad Prism 10.4.2, R and Excel 16.89.1 and prepared figures in Prism, R and Adobe Illustrator 29.7.1. Statistical details are given in the figure legends.

